# Cryo-electron tomography reveals the molecular anatomy of bacterial conjugative junctions

**DOI:** 10.64898/2026.12.08.772235

**Authors:** Shubha Udupa, Mario Delgadillo-Guevara, Doulin C. Shepherd, Matthew D. Johnson, Marc Erhardt, Debnath Ghosal

## Abstract

The rapid spread of antibiotic-resistance genes in bacteria is driven primarily by conjugation, a unidirectional transfer of single-stranded DNA from donor to recipient cells. Despite decades of genetic and biochemical research, the physical framework of the conjugative junction in the DNA transport process has remained elusive. Here we integrated fluorescence imaging, correlative cryo-light microscopy (CLEM) and cryo-electron tomography (cryo-ET) to visualize the architecture of bacterial conjugative junctions *in situ* at nanometer resolution. Cryo-ET of intact mating pairs revealed tight membrane–membrane junctions and outer membrane fusion events between mating pairs that form a continuous cell-to-cell envelope connection at the conjugation site, suggestive of a direct conduit for DNA transfer across the periplasm. We also identified discrete electron-dense structures, consistent with type IV secretion systems (T4SS), at the conjugative junctions. Sub-tomogram averaging resolved the structure of the active T4SS and its intrinsic structural dynamics during active conjugation. These findings provided the first ultrastructural view of conjugative junctions in their near native state and establish a molecular framework for how T4SS mediate DNA transfer between cells during bacterial conjugation.

## Introduction

Bacterial conjugation is a major mechanism of horizontal gene transfer, enabling unidirectional transfer of plasmid or chromosomal DNA from donor to recipient cells and thereby driving bacterial adaptation and the spread of antibiotic resistance (*1–5*). Conjugative DNA transfer is mediated by mobile genetic elements such as integrative and conjugative elements (ICEs) and conjugative plasmids (*6*, *7*), these genetic elements encode three core modules: a DNA processing machinery (the relaxosome), an envelope-spanning type IV secretion system (T4SS), and an extracellular pilus (*8*). Together, these components mobilize single-stranded DNA (ssDNA) across donor and recipient cell envelopes, either through direct cell–cell contact or via a T4SS-associated pilus that bridges distant cells (*2*, *9–11*). Much of our current understanding of the conjugation process stems from work on *Escherichia coli* plasmids F (*4*, *12–17*), R388 (*18–22*), *Salmonella enterica* pKM101 (*23–28*), and the *Agrobacterium tumefaciens* Ti plasmid (*29–33*). F and F-like conjugative plasmids are predominantly found within Enterobacteriaceae and frequently carry antibiotic resistance and virulence determinants in commensal and pathogenic *E. coli* and *S. enterica* (*34*).

Studies of F plasmid-mediated conjugation showed that dynamic extension and retraction of the F pilus-initiated contact between donor and recipient cells, this promoted the formation of a stable mating junction through direct cell–cell contact (*2*, *35–37*). This junction is stabilized by the F-encoded outer membrane protein TraN, which recognizes OmpA or other specific outer membrane receptors on the recipient cell (*15*, *38*, *39*). A pre-initiation complex, in which the relaxosome assembled at the origin of transfer (*oriT*) is pre-associated with the T4SS, has been proposed to exist before transfer begins (*40*). Upon initiation of conjugation, a nucleoprotein complex containing ssDNA is actively translocated into the recipient via the T4SS (*29*). Despite decades of work, an ultrastructural understanding of conjugation in its native cellular context remains elusive. In particular, how are T4SS assemblies and conjugative junctions organized within intact mating pairs, how do they remodel the bacterial cell envelope to establish a continuous translocation conduit, and how do these dynamics drive DNA transfer remain unknown.

Earlier work using low-resolution traditional transmission electron microscopy of F- and RP4-mediated mating aggregates in *E. coli* identified electron-dense zones at the donor–recipient interface, which were interpreted as additional material between the membranes of mating pairs (*35*, *37*, *41*). In these studies, donor and recipient cells were distinguished based on cell shape and the presence of type I pili. Although the limited resolution and harsh sample preparation methods constrained visualization of native membrane organization and substructural features, these studies provided some of the first morphological descriptions of conjugative contacts. Subsequent live-cell fluorescence microscopy visualized the dynamics of ssDNA transfer during F plasmid conjugation, both between cells in direct contact and between physically separated cells via the pilus (*9*, *11*). These studies delineated key steps of the transfer process in *E. coli* and uncovered two distinct modes of DNA transfer, both mediated by the T4SS. Recent single-particle cryo-electron microscopy (cryo-EM) and cryo-electron tomography (cryo-ET) studies have resolved high-resolution structures of diverse conjugative and nonconjugative T4SSs (*13*, *18*, *27*, *42–46*), uncovering conserved architectural principles. However, all of these structures are in their inactive state. Consequently, the organization and dynamics of T4SS assemblies at conjugative junctions and their structural transitions during active translocation remain unknown.

Here, we combined live-cell fluorescence imaging with correlative cryo-light and electron microscopy (CLEM) and high-resolution cryo-ET to visualize the *in situ* architecture of the F plasmid-mediated conjugative junctions formed by *E. coli* and *S. enterica* cells at nanometer resolution. This integrative approach revealed tight membrane-membrane junctions between mating pairs, including structural features consistent with outer membrane remodelling that creates a continuous cell-to-cell envelope connection and resolved spatial organization and structural dynamics of T4SSs in the conjugation environment. By defining the ultrastructure of conjugative junctions in bacteria, our analyses provide an ultrastructural framework for contact dependent conjugation.

## Results

### Fluorescent reporters for the identification of active donor-recipient interactions under cryogenic conditions

To visualize plasmid transfer dynamics, we established a dual-reporter system in which the single-stranded DNA-binding protein SSB fused to the fluorescent protein (FP) mNeonGreen (SSB-FP) allowed tracking of ssDNA translocation and ParB-FP/parS foci formation marked completed plasmid transfer in recipient cells (Fig. 1A-B, Fig. S1A) (*9*, *47*). The expression of fluorescently labelled SSB and ParB proteins did not impair DNA transfer efficiency (Fig. 1E-H). We used the F-like conjugative plasmid pED208, which is a model system for structural studies due to T4SS constitutive expression that increases conjugation rates (*48*, *49*). Live-cell fluorescence microscopy can visualise DNA transfer events in real time, and cryo-ET can resolve ultrastructural details. We developed a CLEM workflow to combine fluorescence microscopy with high-resolution cryo-ET and subtomogram averaging (Fig. S1B).

**Figure 1.**
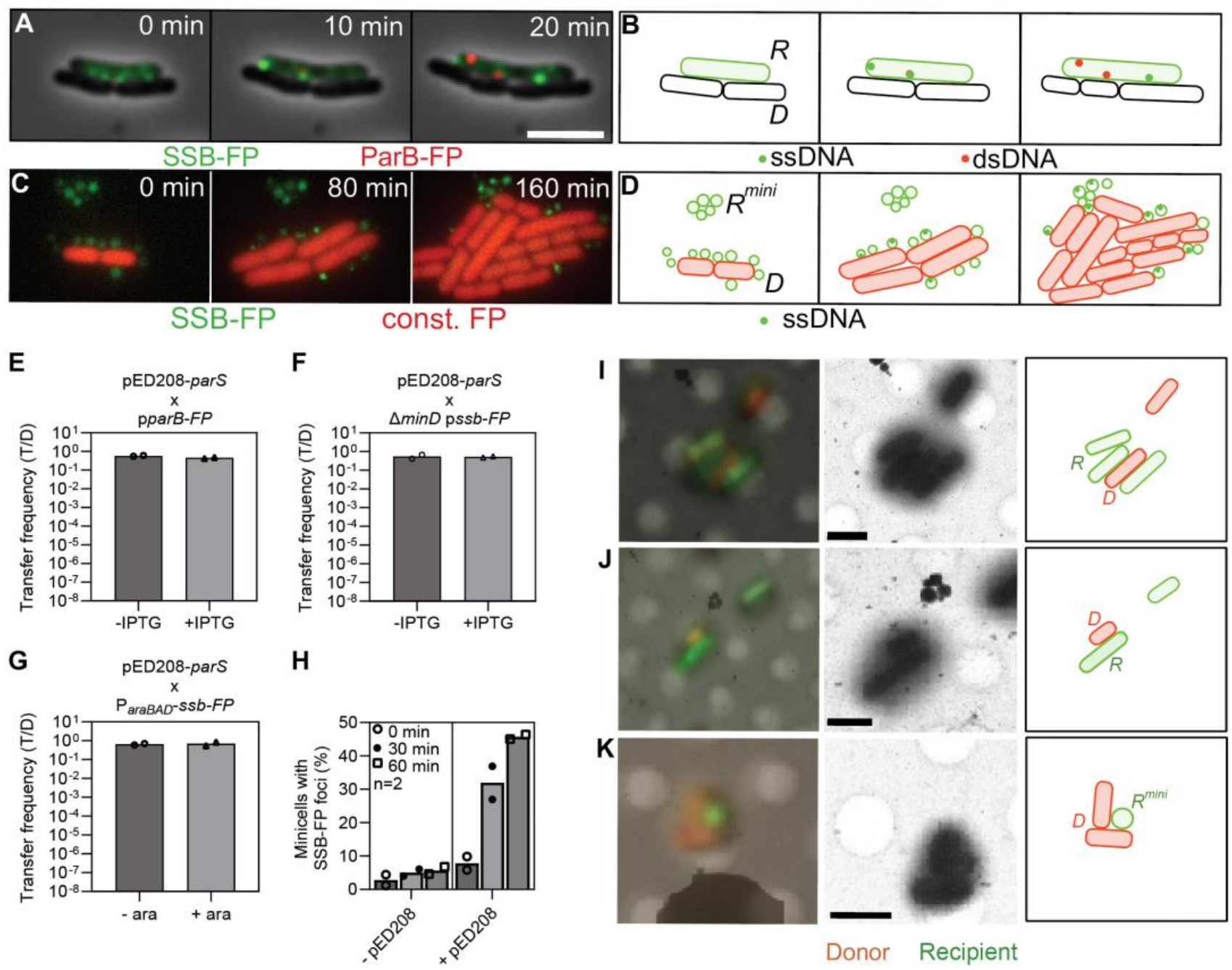
Fluorescent reporter tools for the visualization of plasmid DNA transfer via conjugation. **A)** Time-lapse microscopy experiment of pED208-*parS* transfer from non-fluorescent *E*. *coli* donor cells into recipient cells expressing SSB-mNeonGreen (SSB-FP, green) and ParB-mScarlet-I (ParB-FP, red). **B)** Schematic representation of active DNA transfer sites and conversion of newly acquired plasmid into dsDNA, corresponding to panel A. **C)** Time-lapse microscopy experiment of pED208 transfer into bacterial minicells isolated from *E*. *coli* Δ*minD* strain expressing SSB-FP. The donor strain constitutively expressed mScarlet-I (red). A and B: Scale bar, 5 µm. **D)** Schematic representation of ssDNA plasmid transfer into minicells from a conjugation partner, corresponding to panel C. **E-H)** Conjugation efficiency of donor and recipient pairs used in this study. **E, F)** Transfer efficiency into *E*. *coli* strains expressing IPTG-inducible plasmid-encoded fluorescent reporters SSB-mNeonGreen (E) or ParB-GFP (F). **G)** Transfer efficiency into *E*. *coli* strain carrying chromosomally encoded, arabinose-inducible SSB-FP. Conjugation efficiency in E-G was determined as the number of transconjugants per donor bacterium under non-inducing (-ara or -IPTG) or inducing (+ara or +IPTG) conditions. **H)** Time-course analysis of plasmid transfer into bacterial minicells, measured by SSB-FP foci formation at 0, 30, and 60 minutes after mixing donors lacking (-pED208) or carrying pED208 (+pED208) with purified minicells carrying SSB-FP reporter. Lines in E-H represent the mean of two independent biological replicates (n=2). **I-K)** Cryo-correlative light and electron microscopy of interacting donor-recipient pairs. Left: Overlay of cryo-light microscopy map onto low-magnification TEM image shown in the middle panel (Scale bar, 2µm). Right: Schematic representation of interacting (I and J) donor and recipient WT cells or (K) WT donor and recipient minicells. Red cells represent donor cells; green cells represent recipient cells.

To improve sample thickness and tomogram quality, we used bacterial minicells derived from an *E. coli ΔminD* strain carrying chromosomally encoded SSB-FP as recipients (*50*). In the presence of cells lacking a conjugative plasmid, SSB-FP exhibited diffused cytoplasmic fluorescence within minicells (Fig. S1C; Movie 1). By contrast, upon contact with donor cells carrying the conjugative plasmid pED208, discrete SSB-FP foci formed at the donor–recipient interface indicating ssDNA entry into minicells (Fig. 1C-D; Movie 1). Unlike in normally dividing WT recipient cells, these foci persisted throughout the imaging period, suggesting impaired or incomplete conversion of ssDNA to dsDNA in minicells. To quantify DNA transfer efficiency, we calculated the proportion of minicells in direct contact with donor cells that exhibited SSB-FP foci relative to the total number of minicells neighbouring a donor cell. Conjugation efficiency reached 30% and 45% after 30 and 60 minutes of co-incubation, respectively (Fig. 1F). Together, these results demonstrate that minicells remain competent for conjugative DNA uptake.

To establish conditions that enabled cryo-correlative imaging of actively conjugating *E. coli* cells, donor cells harboring pED208 and fluorescent reporters were co-incubated with either wild-type (WT) *E. coli* MG1655 or minicell recipients in liquid culture for 20 minutes. Cryogenic light microscopy (cryo-LM) imaging revealed frequent instances of direct donor–recipient contact, consistent with mating pair formation (Fig. 1I-K). We observed recipient cells displaying ParB-FP foci, indicating successful plasmid transfer and establishment. In addition to isolated mating pairs, we identified conjugation aggregates composed of clustered donor and recipient cells (Fig. S2, Fig. S3), as well as tightly apposed donor–recipient pairs in a sandwiched arrangement (Fig. 1J). Grid squares containing putative conjugating pairs were marked using finder labels. Corresponding low-magnification atlas images and search maps were acquired by cryo-TEM (Tomography 5 software) and manually aligned with cryo-LM maps (Fig. S3A-E). This cryo-correlative workflow enabled reliable identification and precise targeting of mating pairs for downstream cryo-ET imaging, providing a robust platform for visualizing mating pairs in their near-native cellular context at macromolecular resolution. This system, therefore, provides a simplified platform for visualizing conjugation at high spatio-temporal resolution using fluorescence-based reporters and high-resolution cryo-ET.

**Table 1.** Strains used in this study.

| **Strain number** | **Description** | **Source** |
|---|---|---|
| ***Escherichia coli strains*** |  |  |
| **EM9629** | *E. coli* MG1655 Δ*lacI-A*::*kan* / pEM9034 (pALA2703-*GFP-parB*<sub>P1</sub>) | *Lab collection* |
| **EM12671** | MG1655 Δ*lacI-A*::P<sub>*rpsM*</sub>-*mScarlet-I* |  |
| **EM13060** | *E. coli* JE2571 / pEM9404 (pED208::*parS*P1-*frt-cat-frt* after *traX*) / pEM8315 (pKH70-P<sub>*rpsM*</sub>-*mCherry2-L*) | *Lab collection* |
| **EM13061** | *E. coli* JE2571 / pEM13061 (pED208::P<sub>*rpsM*</sub>-*mNeonGreen- frt-kan-frt* after *traX*) | *Lab collection* |
| **EM16046** | MG1655 Δ*minD*::*frt* / pEM15921 (pZA21-P<sub>*lacI*</sub><sup>*Q*</sup>-*ssb*-SAGASA-*mNeonGreen*) | This study |
| **EM17207** | MG1655 Δ*araBAD*::*ssb*-SAGASA-*mNeonGreen* | This study |
| **EM17916** | MG1655 Δ*araBAD*::*ssb*-SAGASA-*mNeonGreen* / pEM10686 (pKH70-P<sub>*rpsM*</sub>-*mScarlet-I*) | This study |
| **EM17917** | MG1655 Δ*araBAD*::*ssb*-SAGASA-*mNeonGreen* / pEM9404 (pED208::*parS*<sub>P1</sub>-*frt-cat-frt* after *traX*) / pEM10686 (pKH70-P<sub>*rpsM*</sub>-*mScarlet-I*) | This study |
| **EM17315** | MG1655 Δ*araBAD*::*ssb*-SAGASA-*mNeonGreen* Δ*minD*:: *frt-kan-frt* | This study |
| **EM19081** | *E. coli* BW25113 *mreB*<sub>A125V</sub> Δ*yhdE*::*cat* / pEM9327 (pED208::*frt-kan-frt* after *traX*) | This study |
| ***Salmonella enterica* sv. Typhimurium LT2 strains** |  |  |
| **EM18727** | Δ*minD*::FRT Δ*flhDC*::FRT Δ*invH-sprB*::FRT Δ*araBAD*1091::*ftsZ*<sup>+</sup> *att*P22::*tetRA* (TcR) / pEM9327 (pED208::FKF, KanR) / pEM18585 (pSB1C3-P<sub>*rpsM*</sub>-*mNeonGreen-oriT*<sup>pED208</sup>, CmR) | This study |
| **EM13229** | Δ*araBAD1*396::*mCerulean att*P22::*tetRA* / pEM9404 (pED208::*parS*P1-frt-*cat-frt* after *traX*) | *Lab collection* |
| **EM13165** | Δ*araBAD1*396::*mCerulean att*P22::*tetRA* / pEM12934 (pED208::*parS*P1-*frt*after *traX* Δ*traA*::*frt*) | *Lab collection* |
| **EM17860** | LT2 / pEM17858 (pED208::*frt-cat-frt* Δ*traB*::*tetRA* (Δaa128-162)) / pKD46 | *Lab collection* |
| **EM18266** | LT2 / pEM18266 (pED208:: *frt-cat-frt* Δ*IS*2::*tetRA*) | *Lab collection* |

**Table 2.**
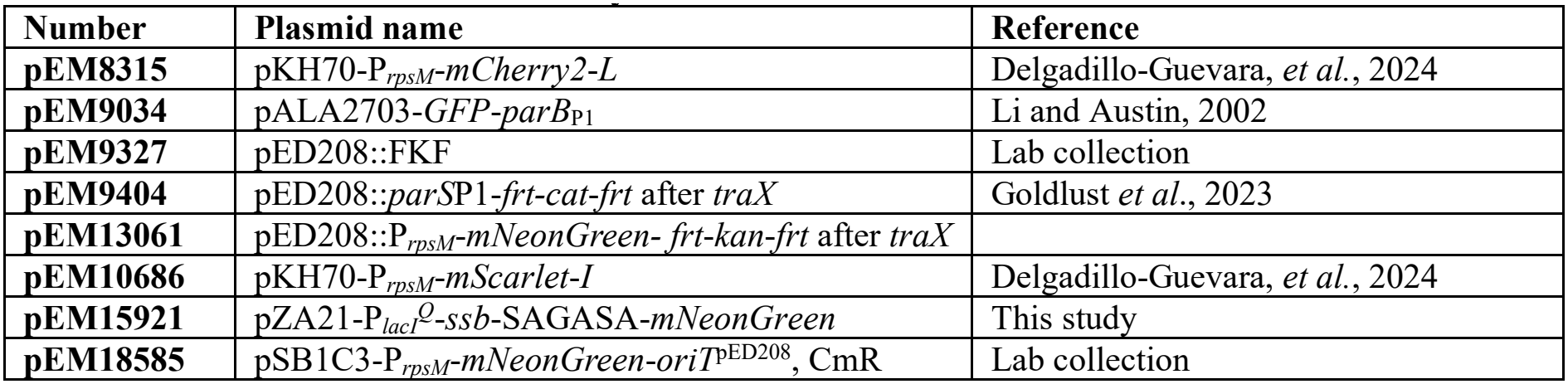
Plasmids used in this study.

| **Number** | **Plasmid name** | **Reference** |
|---|---|---|
| **pEM8315** | pKH70-P<sub>*rpsM*</sub>-*mCherry2-L* | Delgadillo-Guevara, *et al.*, 2024 |
| **pEM9034** | pALA2703-*GFP-parB*<sub>P1</sub> | Li and Austin, 2002 |
| **pEM9327** | pED208::FKF | Lab collection |
| **pEM9404** | pED208::*parS*P1-*frt-cat-frt* after *traX* | Goldlust *et al*., 2023 |
| **pEM13061** | pED208::P<sub>*rpsM*</sub>-*mNeonGreen- frt-kan-frt* after *traX* |  |
| **pEM10686** | pKH70-P<sub>*rpsM*</sub>-*mScarlet-I* | Delgadillo-Guevara, *et al.*, 2024 |
| **pEM15921** | pZA21-P<sub>*lacI*</sub><sup>*Q*</sup>-*ssb*-SAGASA-*mNeonGreen* | This study |
| **pEM18585** | pSB1C3-P<sub>*rpsM*</sub>-*mNeonGreen-oriT*<sup>pED208</sup>, CmR | Lab collection |

**Table 3.**
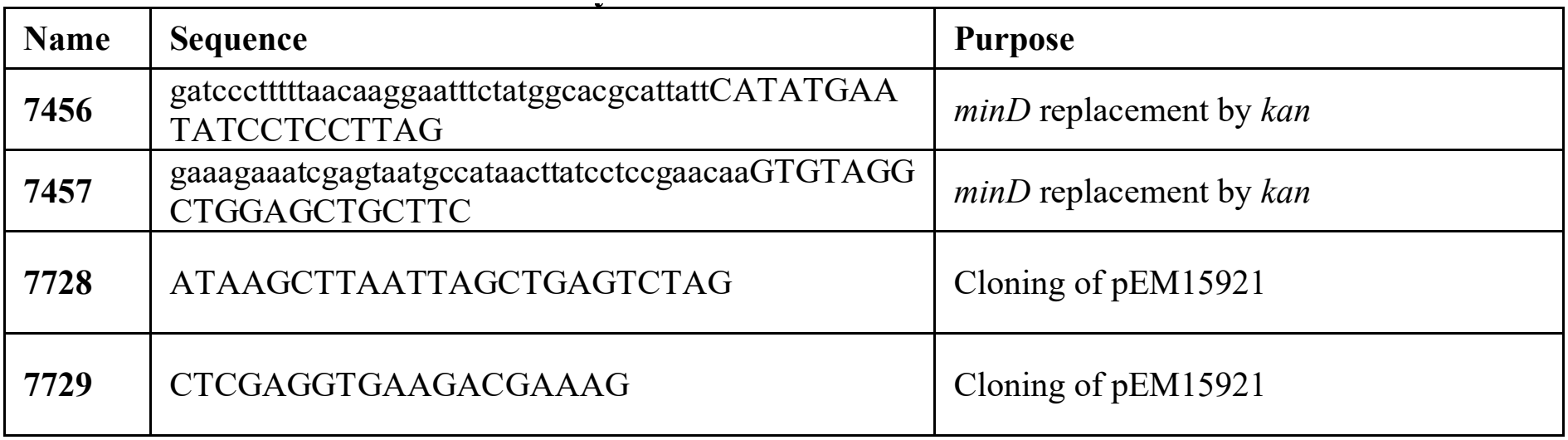
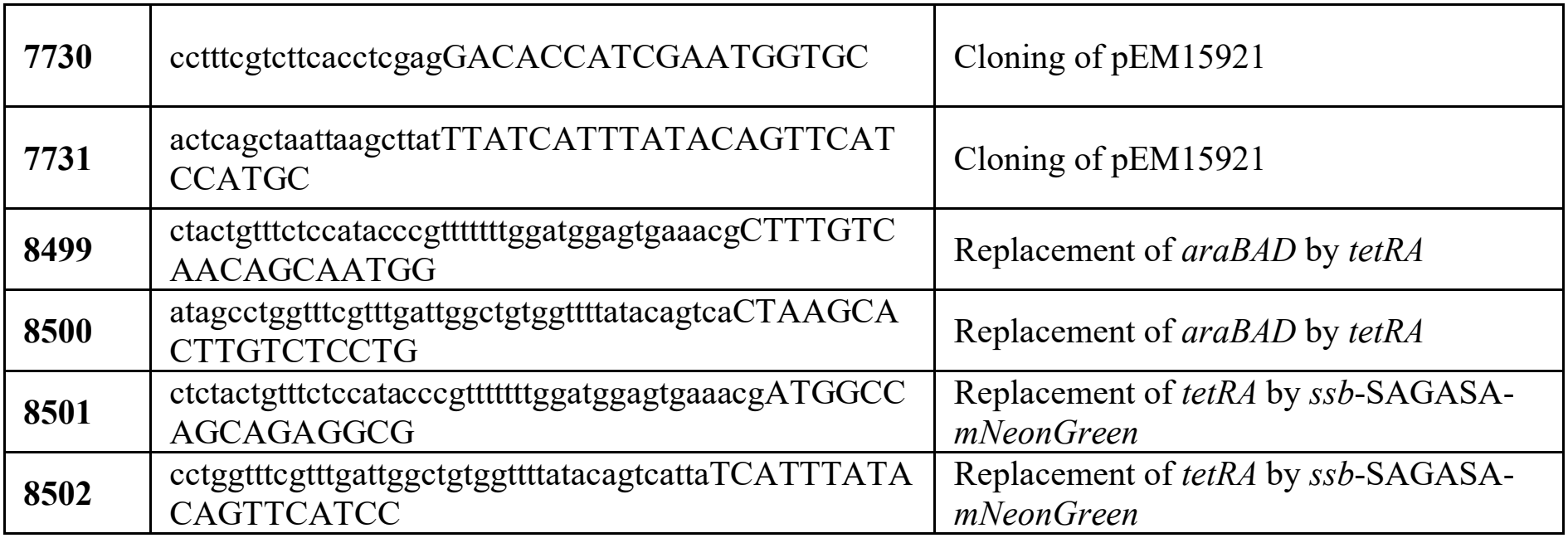
Primers used in this study.

### CLEM and cryo-ET reveal ultrastructural details of conjugative junctions

We combined CLEM and cryo-ET to visualize the ultrastructural details of the conjugative interface of *E. coli* mating pairs that were pre-identified via cryo-LM. We first analyzed conjugation between WT *E. coli* donor and recipient cells, with the donor harbouring the pED208 plasmid. Tomographic slices of reconstructed volumes showed that the outer membranes (OMs) of donor and recipient cells were in intimate membrane-membrane contact, forming tightly packed membrane junctions (Fig. 2A, C, E, G; Movie 2-3). Three-dimensional (3D) segmentation analysis of tomograms further illustrated the crowded spatial arrangement of the donor and recipient cells (Fig. 2B, D, F, H; Movie 2–3). To confirm that this apposition of donor and recipient cells was a specific feature of mating pair or conjugative junction formation, we examined control samples consisting of *E. coli* cells lacking the pED208 plasmid. In these controls, we observed no mating junctions or membrane fusion events; instead, neighbouring cells were separated by intercellular gaps of 25–45 nm (Fig. S4A–D; Movie 4, 5; Table 4).

**Figure 2.**
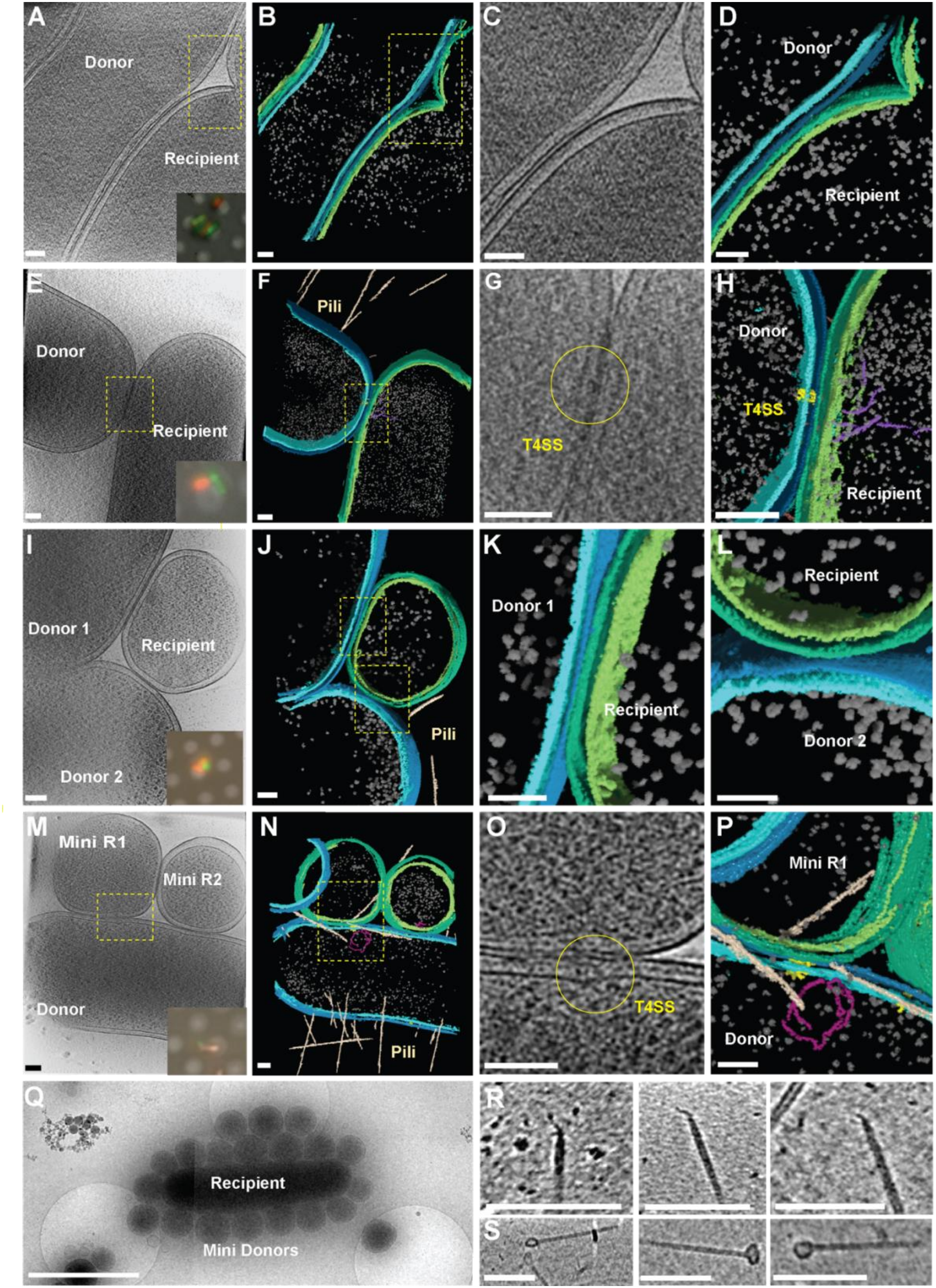
Cryo-ET analysis of mating pairs revealed ultrastructural details of the conjugative junctions. **A)** A tomographic slice of a lateral mating pair formed between an *E. coli* WT donor cell (center) and two recipient cells (flanking the donor) depicting the tight conjugative junction (yellow dotted box). Inset: Cryo-LM correlation of the tomogram shown in A. **B)** Segmented 3D volume of tomogram showed in A. **C-D)** Enlarged view of the boxed region from A and B, respectively. **E)** A tomographic slice of an orthogonal mating pair formed between WT *E. coli* donor (left) and recipient cells (right vertical) showing a tight conjugative junction (yellow dotted box). Inset: Cryo-LM correlation of the tomogram shown in E. **F)** Segmented 3D volume of tomogram showed in E. **G-H)** Zoom-in view of the boxed region from E and F, respectively. **I)** A 2D slice through a 3D volume of a mating pair formed between two *E. coli* WT donor cells (left) and a recipient minicell showing tight conjugative junctions (yellow dotted box). Inset: Cryo-LM correlation of the tomogram shown in I. **J)** Segmented 3D volume of tomogram showed in I. **K-L)** Zoom-in view of boxed regions from J. **M)** A slice through a cryo-tomogram of a mating pair formed between two WT *E. coli* donors with two recipient minicells (centre) showing the tight conjugative mating junctions (yellow dotted box). Inset: Cryo-LM correlation of the tomogram shown in M. **N)** Segmented 3D volume of tomogram showed in M. **O-P)** Enlarged view of boxed regions from M and N, respectively. Pili (sandy yellow) are mostly positioned away from the conjugative interface. **Q)** A mating consortium formed between minicells purified from a *S. enterica* donor strain carrying pED208 (Donor minicells) around a skinny recipient *E. coli* cell. **R)** Representative thin pilus tip (hook-like) and **S)** knob-like structures observed at the distal end of the pED208 conjugative pilus. The segmentation analysis of the volume shown here highlights the donor OM in Pacific blue, the inner membrane in cerulean, the recipient OM in lagoon green, and the inner membrane in lime green. Pili are highlighted in sandy yellow. Nucleic acid-like densities are highlighted in pink. T4SS and ribosomes are highlighted in yellow and grey, respectively. Scale bar: 100 nm (A-P, R-S), Q: 2 μm.

**Table 4.** Number of events analysed for donor-recipient interaction. Total number of reconstructed tomograms: 72 (WT donor to WT recipients) and 66 (WT donor to minicell recipients)

| **Observation** | **No. of Observation** |
|---|---|
| Total conjugative junctions | 135 |
| WT to WT junction | 69 |
| WT to Minicell junction | 66 |
| Control set of bacterial cells without pED208 | 15 |
| Parallel/lateral conjugative junction | 40 |
| Orthogonal conjugative junction | 15 |
| Mating consortium | 10 |

Cryo-ET analysis of *E. coli* mating pairs revealed that conjugative junctions could predominantly form in two spatial orientations – lateral and orthogonal. In the lateral configuration (40 out of 69 conjugative junctions), donor and recipient cells are aligned parallel to each other, establishing an extended membrane–membrane interface (Fig. 2A–D; Movie 2; Table 4). This could lead to multiple transfer events along the contact interface, as exemplified by the multiple transfer events observed in Fig. 1A. In contrast, in the orthogonal configuration, the donor cell is positioned perpendicularly to the lateral surface of the recipient, forming a conjugation junction (15 out of 69 conjugative junctions) at the point of contact (Fig. 2E–H; Movie 3; Table 4).

To gain higher-resolution insights into the architecture of the conjugative junction, we optimized conjugation between WT *E. coli* donor cells and purified recipient minicells, which are ideal for cryo-ET studies due to their smaller size and simplified morphology (*50*). WT donor and recipient minicells resulted in thinner ice thickness and better-quality tomograms. Using the same cryo-correlative workflow described above, we performed cryo-LM followed by cryo-ET on vitrified WT–minicell mating pairs (Fig. S3F-I). 3D reconstructions of tomograms revealed similar tight donor–recipient junctions (Fig. 2I–P; Movie 6-7), with the outer membranes of the interacting cells tightly apposed. The overall morphology of the junction closely resembled that observed in WT–WT mating pairs. These data confirm that minicells, despite lacking chromosomes and having a limited cytoplasmic volume, form well-structured conjugative junctions morphologically indistinguishable from those formed with full-sized recipient cells.

In addition to these binary interactions, our cryo-ET reconstructions uncovered multi-partner conjugation consortiums. In some cases, a single recipient cell was engaged simultaneously with two or more donor cells at different locations along its surface (Fig. 2I–J; Movie 6), whereas in other instances, a single donor cell established independent junctions with two or more distinct recipients (Fig. 2A–B, M–N; Movies 2 and 7; Table 4). Intriguingly, for the WT–minicell combination, we occasionally observed corncob-like consortia, in which multiple donor minicells cluster around a central recipient, possibly forming several conjugative junctions (Fig. 2Q).

Our cryo-ET analyses of the mating pairs showed that plasmid-encoded F pili were mostly absent at the conjugative interface. Although pED208 has been shown to result in expression of more than ten pili per cell (*12*), their spatial distribution during active conjugation had not been systematically examined. While studies on the canonical F plasmid report pili distributed across the entire cell surface, with enrichment near mid-cell position (*11*), the distribution of pED208 pili during mating remained unclear. To investigate this, we examined 72 cryo-tomograms of WT donor–recipient mating pairs, as well as 66 tomograms of donor–minicell pairs. Across these datasets, we rarely observed F pili near the conjugation interface (Fig. 2A–F, Fig S5A-D; Movies 2-3, 8-9 and Table 5). Only in 3 of 135 mating pairs short pili were observed at the conjugative junction. In an additional 7 of 135 cases, pili were observed near the conjugative junction but were oriented away from the contact interface rather than being located at the junction itself (Fig. 2M–N; Table 5). In contrast, WT donor cells imaged in the absence of recipient exhibited F-pili distributed across the cell surface (Fig. S5E-H; Movies 10-11), which further strengthens earlier studies that suggested that the T4SS pilus retracts at conjugative junctions. In conjugating donor cells, we frequently observed a distinct bulb or hook-like density at the distal end of the conjugative pilus (Fig. 2R-S, S5I-J).

**Table 5.** Morphological features observed in the same tomograms as **Table 4**.

| **Features** | **No. of times observed in tomograms** |
|---|---|
| OM fusion | 8 |
| Hemi fusion | 7 |
| Multiple OM fusions | 3 |
| T4SS at conjugative junction | 10 |
| Multiple T4SS at a single junction | 4 |
| Plasmid like density | 4 |
| pED208 pili away | 7 |
| pED208 pili short | 3 |
| Stich density | 2 |
| Stapler density | 2 |

Together, these observations provide the first *in situ* ultrastructural characterization of conjugative junctions in their native hydrated state and offer insights into formation of large conjugative network. Our data also confirms that T4SS pilus is retracted at the conjugative junctions, thereby supporting intimate contact between conjugating cells driving efficient DNA transfer.

### Transenvelope fusion channels are formed at the conjugative junctions

Our cryo-ET analyses of *E. coli* mating pairs further revealed that the OMs of donor and recipient cells undergo membrane fusion at the conjugative junction, forming a continuous transenvelope fusion channel that bridges the two conjugating cells (Fig. 3A-C; Movie 12). Similar OM fusion events were observed in mating pairs involving WT donors and recipient minicells (Fig. 3E–I, Fig. S6A-F; Movie 13-14; Table 5)

**Figure 3.**
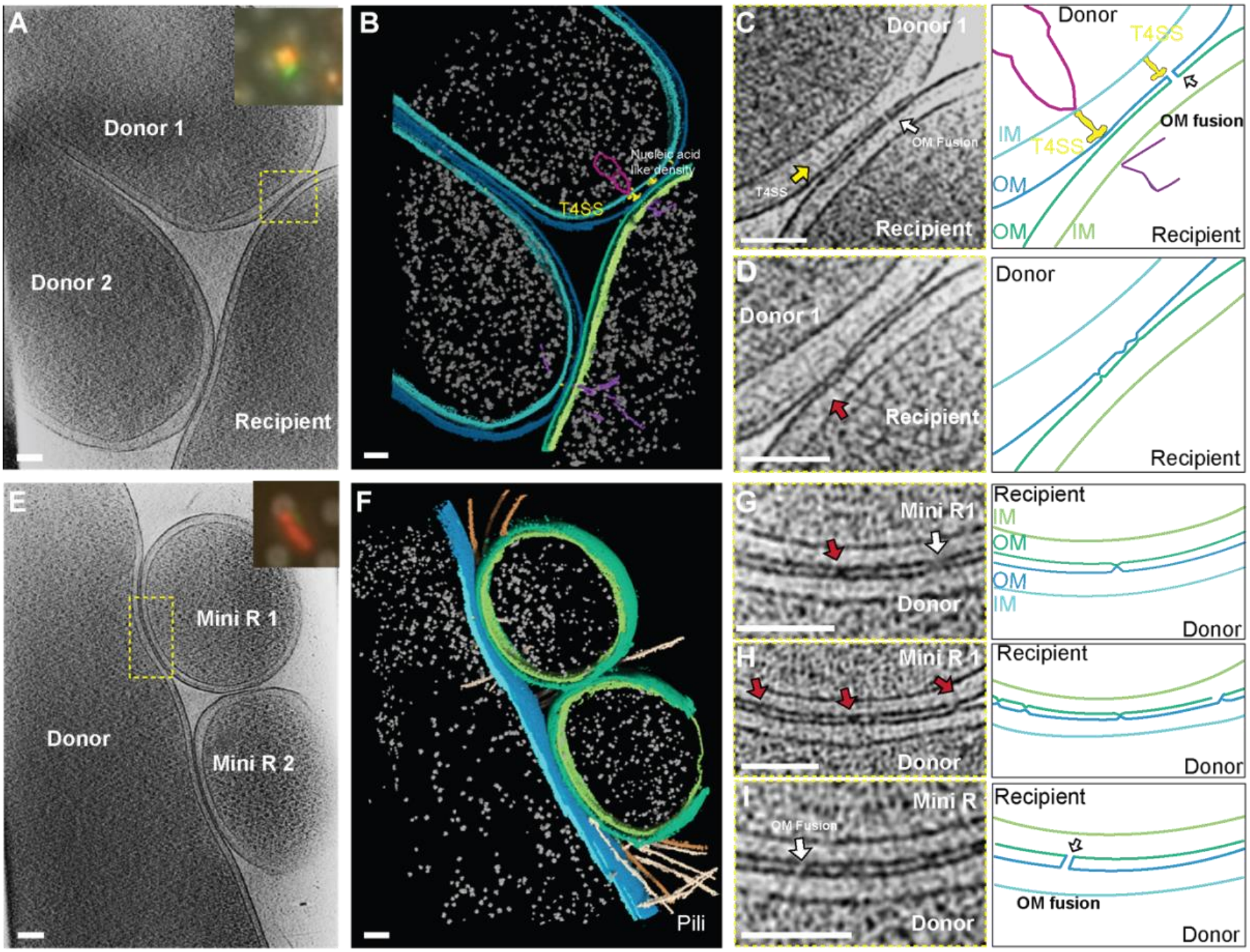
Cryo-ET imaging of the mating pairs uncovered OM fusions at the conjugational junction. **A)** 2D slice through a 3D tomogram and **B)** segmented volume of *E. coli* WT mating pair: two donors (upper) interacting with one recipient (lower), highlighting the conjugational junction at both interacting points. Inset: Cryo-LM correlation of the tomogram shown in A. **C)** Magnified view of conjugative junction (yellow dotted box in A) showing the OM fusion (white arrow) and T4SSs at the conjugation junction. **D)** Hemi-fusion of OMs at the conjugation junction (red arrow) in a different plane within the same boxed region in A forming an ‘X’ density and its schematic representation (right panel) **E)** A tomographic slice and **F)** segmented volume depicting the conjugative junctions formed between an *E*. *coli* WT donor and two recipient minicells (Mini R). Inset: Cryo-LM correlation of the tomogram shown in E. **G)** Enlarged view of conjugative junction shown in E (yellow dotted box, left panel) and its schematic representation (right panel) showing the hemi-fused OMs of mating pair (red arrows). The segmentation analysis of the volume shown here highlights the donor OM in Pacific blue, the inner membrane in cerulean, the recipient OM in lagoon green, and the inner membrane in lime green. Pili are highlighted in sandy yellow. Flagella are highlighted in brown. Nucleic acid-like densities are highlighted in pink. T4SS and ribosomes are highlighted in yellow and grey, respectively. Scale bar: 100 nm (A-I).

The transenvelope fusion channel appears to result from coordinated outward protrusions of the donor and recipient OMs that bend toward one another and merge, forming a continuous channel at the junction (Movie 14). This channel is ∼10 nm in diameter (peak-to-peak), with an internal lumen of ∼4 nm (Fig. S6A, D). Multiple morphological states of membrane fusion were captured across the dataset, which possibly indicates different stages of interaction. These include bending and merging of OMs along extended regions of the conjugative junction (Fig. 3G–H; Movie 7) and configurations where the membranes from both partners form an ‘X’-shaped intersection at the fusion point (Fig. 3D, G-H), potentially representing a hemifusion intermediate. In few tomograms (n=4), we also observed multiple independent OM fusion sites (n=3) within a single junction (Fig. 3G, I; Table 5). Notably, one of the fusion sites contained additional electron-density within the lumen (Fig. S6F; Movie 8). Electron dense features were previously speculated at the conjugative junction in conventional TEM studies as representing a “plasma bridge” or transport intermediate (*37*, *51*).

To further investigate membrane remodelling during conjugation, we labelled the OMs of donor cells with the lipophilic dye NileRed prior to mating with unlabelled recipient cells (*52*). Plasmid transfer was monitored simultaneously using the ParB-FP/*parS* reporter system (Fig. 4A). We reasoned that membrane remodelling would lead to lipid mixing either locally or across the tightly apposed membranes and associated NileRed would redistribute to recipient cells followed by plasmid transfer. Similar lipid mixing has also been shown in RK2 conjugating *E. coli* mating pairs (*52*). Donor *S. enterica* cells carried either WT pED208, or derivatives lacking the pilus structural gene *traA* or the cell envelope–spanning complex protein *traB*. In addition, a pED208 derivative lacking the transposable element *IS*2, resulting in reduced *tra* gene expression, was used as a low transfer frequency control. We note that NileRed labelling of donor cells was heterogeneous for unknown reasons. Donor cells after NileRed treatment were allowed to mate with recipient cells, and conjugation mixes were imaged after 60 min co-incubation. Recipient cells mated with WT pED208 donors displayed increased NileRed fluorescence compared with recipients incubated with Δ*traA,* Δ*traB* or Δ*IS2* controls (Fig. 4B-C). Comparable NileRed transfer was observed in both transconjugant and non-transconjugant recipient cells, indicating that lipid mixing occurs during any donor/recipient contact and is not restricted to cells that complete conjugation.

**Figure 4.**
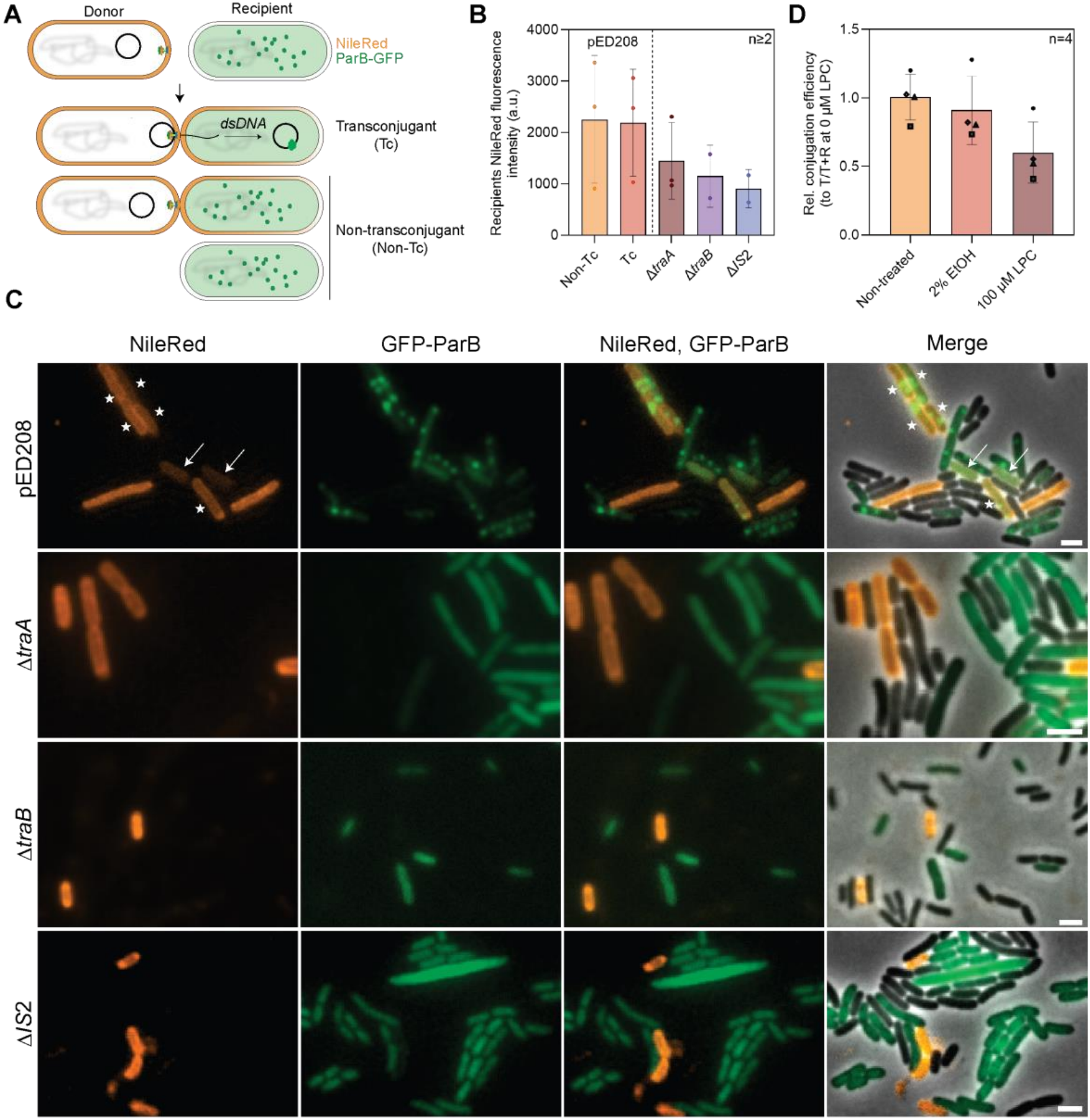
Lipid mixing/membrane remodelling occurs during pED208 encoded conjugation. **A)** Schematic representation of the lipid transfer. Labeled donor cells transfer NileRed to recipient cells during tight cell-cell contact. During this interaction, successful DNA transfer can be monitored by the formation of GFP-ParB foci, identifying transconjugants cells (Tc). Recipient cells that do not receive the plasmid, due to either unsuccessful plasmid transfer or lack of donor interaction, are considered non-transconjugants (non-Tc) and do not display GFP-ParB foci. B) Quantification of NileRed fluorescence in recipient population. Bars represent the mean fluorescence intensity in recipient cells co-incubated with donors carrying WT pED208 (pED208), or Δ*traA*, Δ*traB*, Δ*IS*2 mutants, from at least two independent biological replicates. Data points represent the mean fluorescence of ≥500 single bacteria per replicate. C) Representative fluorescence images of *S. enterica* donor cells carrying pED208-*parS* WT (lane 1), pED208*-parS* Δ*traA* (lane 2), pED208 *ΔtraB* and pED208 Δ*IS*2 (lane 4) were labelled with NileRed (orange) and allowed to mate with recipient cells expressing GFP-ParB (green). Representative merged images show NileRed-positive recipient cells (indicated with white arrows) as well as NileRed-positive transconjugants (indicated with stars). Scale bar: 2 µm. D) Conjugation efficiency in the presence of the membrane fusion inhibitor lysophosphatidylcholine (LPC). Bar plot represents conjugation efficiency in 2% EtOH or 100 µM LPC, normalized to the untreated sample. Bars represent the mean of four independent biological replicates; individual data points are shown.

To further investigate the requirement of membrane fusions for conjugation, we assessed conjugation efficiency in the presence of the positive membrane curvature inducing lipid lysophosphatidylcholine (LPC), which restricts membrane fusions. Treatment with 100 µM LPC reduced conjugation efficiency by approximately 25% relative to untreated cells (Fig. 4D), supporting a role for membrane remodelling in efficient DNA transfer.

Together, these results provide the first high-resolution evidence of outer membrane fusion and formation of a transenvelope channel during bacterial conjugation, revealing a previously uncharacterized structural feature of the conjugative junction.

### Structural dynamics of the bacterial T4SS during conjugation

Cryo-ET of *E. coli* mating pairs revealed the detailed molecular anatomy of the conjugative junction. Our tomograms also revealed multiple pED208-encoded F-type T4SSs (F-T4SS) embedded in the donor cell envelope at sites of direct contact with recipients (Fig. 3A–C, Fig. 5A, C; Fig. S6G–I; Movie 7,12). Individual T4SS particles had key structural features, including the outer membrane core complex (OMCC), a central periplasmic cylinder spanning the periplasmic space, and in some cases the inverted “V-shaped” inner membrane complex (IMC) (Fig. S6G-I; Movie 7). Strikingly, few tomograms (n=4) revealed clusters of T4SSs, often three, at the donor–recipient interface, typically positioned beneath regions of outer membrane hemifusion or complete fusion (Fig. S6I; Movie 7; Table 5). This spatial arrangement is consistent with localized and potentially coordinated T4SS deployment at membrane fusion sites to facilitate DNA translocation.

**Figure 5.**
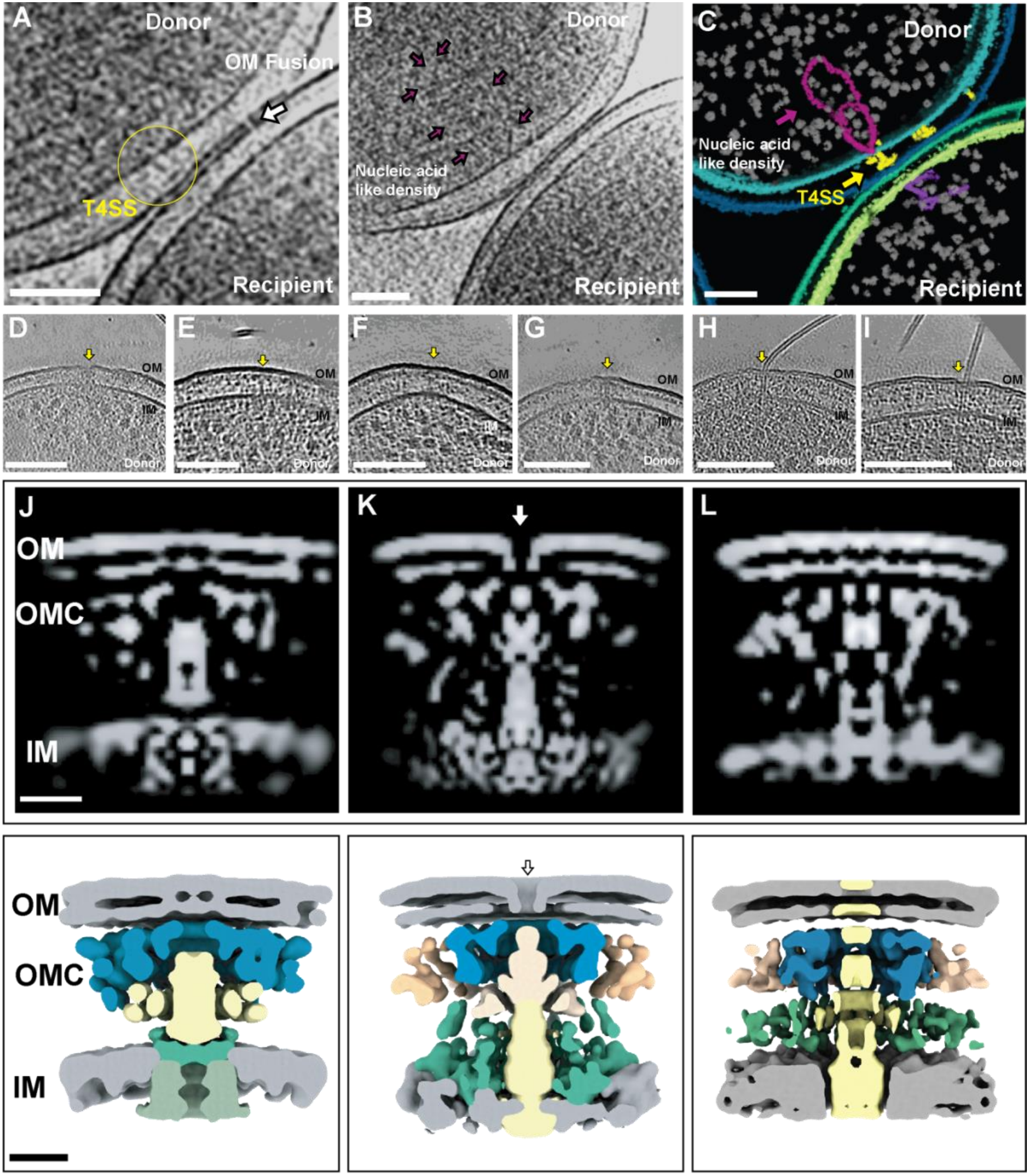
Cryo-ET reveals the structural framework of the conjugative junction. A-B) Different tomographic slices of the same conjugative junction (shown in Fig.3A) showing the T4SS at the donor membrane (yellow circle) and the ‘V’ shaped nucleic acid-like density attached to the donor IM (indicated by pink arrows). OM fusion is highlighted with the white arrow. **C)** 3D segmentation of the tomogram showing T4SS (yellow arrow) in the donor cell membrane and showing ‘V’ shaped density (pink arrow) attached to the inner membrane of the donor. **D-I)** Tomographic slices of the *S. enterica* donor minicells in conjugative mixture showing T4SS in cell membrane. Scale bar: 100 nm (A-I). **J-L)** Multi-reference class averages T4SS from the active conjugating environment. Top panel - Central slice of the sub tomogram averages of T4SS obtained from multi-reference classification. Bottom panel - 3D cross section view of the averages in the top panel showing architecture of OMCC (blue), central stalk (yellow), OMCC associated densities (light orange), stalk associated densities (green) and OM and IM (grey). White colored arrow indicates the opening of the donor membrane. Scale bar = 10 nm. The segmentation analysis of the 3D reconstruction shown in C highlights the donor OM in Pacific blue, the inner membrane in cerulean, the recipient OM in lagoon green, and the inner membrane in lime green. Pili are highlighted in sandy yellow. Nucleic acid-like densities are highlighted in pink. T4SS and ribosomes are highlighted in yellow and grey, respectively.

To characterize the architecture and structural dynamics of the active T4SS during bacterial conjugation, minicells isolated from a donor strain harbouring the conjugative plasmid were mated with skinny (an *mreB* mutant (*50*, *53*)) *E. coli* recipient cells. With minicells as the donor and skinny *E. coli* cells as the recipient, we achieved high signal to noise ratio (SNR) and better-quality tomograms. Subtomogram averaging of the T4SS from the donors in the conjugation mix revealed a high degree of structural diversity, with several previously uncharacterised conformational states of T4SS (Fig. 5D-L, Fig. S7; Movie 15-17). One prevalent and structurally distinct class (Fig. 5J, Table 6; row 1) features an OMCC sealed by a disc or plug-like density occluding the outer membrane opening. This conformation is associated with a slight inward bending of the outer membrane, a central stalk connecting the OMCC to the IMC (Fig. 5J, Fig. S7A, D; 57 subtomograms). This structure extends 20 nm across the cell envelope. This class closely resembles the previously described F1/CH complex(*13*). A second class (Fig 5K; Table 6 row 2) displays a considerable rearrangement of the OMCC, characterized by the loss of the disc/plug density and formation of a 4 nm pore through the OM. In this state, the OM is bent inward, and a continuous opening extends from the OMCC through the OM. Additional uncharacterized densities decorate the OMCC, and a collar-like density encircles the lower part of stalk (Fig. 5K, Fig. S7B, E; 63 subtomograms). Notably, the peripheral densities of the OMCC are bent downward away from the OM. This putative open/active state average measures 25 nm across the cell envelope.

**Table 6.** Number of particles associated with T4SS conformations shown in this study. Subtomograms were extracted from 233 tomographic reconstructions from a minicell donor WT recipient conjugation mix.

|  | **Structure/class** | **Fig./Fig.S** | **No. of Subtomograms** |
|---|---|---|---|
| 1 | Closed T4SS/F1 CH | Fig.4J | 63 |
| 2 | Open OMCC T4SS | Fig.4K | 57 |
| 3 | Tube/stalk like T4SS | Fig.4L | 164 |
| 4 | Closed II T4SS | Fig.SG | 82 |
| 5 | Closed III T4SS | Fig.SH | 81 |
| 6 | Bent OMCC T4SS | Fig.SI | 27 |
| 7 | Longer tube/stalk | Fig.SJ | 293 |

A third class (Fig. 5L; 164 subtomograms) is distinguished by a discontinuous stalk shifted closer to the OM. The OMCC reorganizes to envelope the stalk and is surrounded by peripheral densities. The stalk itself is decorated with additional densities that appear to interact with collar-like features surrounding it (Fig. 5L, Fig. S7C, F). The complete T4SS extends to a length of 23 nm across the cell envelope. Additional stable classes of the T4SS were also identified, including structures displaying a plug density sealing the OM opening (Fig. S7G, J) or partial OM opening (Fig. S7H-I). Some of these classes also showed stubby densities near the OM gate (Fig. S7I, J).

In addition to the subtomogram averages, individual T4SS particles from donor cells in the mating pairs also showed interesting structural features. For example, we observed a previously uncharacterized “V”-shaped cytoplasmic density anchored to the inner membrane directly beneath T4SS machines at the conjugative interface (Fig. 3A–B, Fig. 5B–C, Fig. S6J-K; Movie 7, 12). This structure, consistent with nucleic acid–like densities, loops back into a circle density in the cytoplasm and was only detected in conjugating donors (Fig. 5B-C). However, at the current resolution we cannot confidently assign these densities as plasmid DNA. Although the identity of these densities remains undetermined at current resolution, they may represent incoming ssDNA–protein complexes, components of the coupling protein–relaxosome system, or other early DNA reception intermediates. Collectively, these observations provide a high-resolution, near-native view of the conjugative interface, revealing coordinated spatial organization of the T4SS and its structural dynamics.

### Additional ultrastructural features of the conjugative junction

In addition to T4SS nanomachines and membrane fusion events, our cryo-ET reconstructions of WT mating pairs revealed multiple previously uncharacterized structural features at the conjugative junction. In few 3D tomograms (n=4), we observed long, thin, line-like densities, resembling a “stapler pin”, that spans between the donor and recipient periplasmic space. These structures are oriented perpendicular to the conjugation interface and bridge the two cells at the site of contact (Fig. S8A-D, K; Movie 18; Table 5). In other mating pairs, we identified ‘stitch-like’ electron-dense connections at the donor–recipient interface (Fig. S8E–H, J; Movie 19), possibly suggesting additional stabilization mechanisms or possibly proteinaceous linkers at the junction.

Furthermore, we detected channel-like densities connecting the donor and recipient outer membranes, likely representing intermediate or stable fusion conduits (Fig. S8K upper). In the same tomogram, we also observed a channel being partially formed (Fig. S8K lower; Movie 18). Furthermore, we observed additional features associated with inner membrane and cytoplasmic streak like densities in recipient cells in the mating pair (Fig. S8L-M; Movie 12). Together, these observations expand our understanding of the conjugative junction architecture, suggesting the presence of proteinaceous bridges, membrane channels, and cytoplasmic rearrangements that accompany or facilitate DNA transfer during bacterial conjugation.

## Discussion

Here, by integrating cryo-correlative light and electron microscopy, cryo-electron tomography and subtomogram averaging, we provide the first *in situ* ultrastructural view of bacterial conjugation. This combined approach allowed us to directly visualize *E. coli* mating pairs in their near-native hydrated state and to follow defined stages of the conjugation process with both spatial and temporal precision. Our dual reporter system and cryo-LM enabled targeted identification of actively conjugating cells, while cryo-ET resolved the ultrastructural details of the conjugative junction, its spatial organization, and the structural dynamics of the T4SS machinery. The tight junctions resolved by cryo-ET in our study show reproducible architecture across mating pairs, supporting their interpretation as specific conjugative contacts. Notably, we observe outer-membrane fusions between mating partners that establish a continuous transenvelope channel at the conjugation site. We observe fewer T4SS-associated pili in the vicinity of the junctions consistent with a role for pili in stabilizing the mating pair and retraction upon mating pair formation. Lateral tight junctions are often elongated and continuous and are marked by distinct bridging densities together with hemifusion intermediates and complete outer-membrane fusion events. Although our current resolution does not allow assignment of some of these “unknown” bridging densities to known mating-pair stabilization proteins, the recurring architectural features are consistent with specialized assemblies that maintain intimate membrane contact during conjugation. Further, lateral junctions are observed more frequently than other geometric arrangements (Table 4), suggesting that extended lateral contacts may represent a more stable configuration for sustaining conjugative interactions (*54*). Interestingly, we observed a dividing recipient cell engaged in a tight conjugative junction with a donor cell, indicating that conjugation is compatible with recipient cell division and is not restricted to a specific stage of the recipient cell cycle. This is consistent with prior work showing that conjugative DNA transfer can occur throughout the recipient cell cycle (*9*). We also detect multi-partner junction formation and, within donor cell envelope, multiple F-type T4SS assemblies associated with distinct junction sites (Fig. 2A-N; Fig. 3E,F). Together, these observations support a model in which a single donor can establish multiple spatially separated conjugation interfaces, potentially enabling parallel transfer to multiple recipients and maximizing the horizontal gene transfer capacity. This is also consistent with our observation of single WT donor engaging with several minicell recipients.

A key feature of bacterial conjugation revealed by our cryo-ET analysis is the formation of transenvelope fusion channels at the conjugative junctions. Remodelling of lipid bilayers during OM fusion is an energetically demanding process (*55*, *56*), suggesting that active mechanisms must facilitate this process. Based on the proximity of F pili to the junction, we propose that pili help to overcome the initial barrier by bringing donor and recipient membranes into sustained, tight contact that permits local alignment of OMs from conjugating cells. Consistent with this model, we observe several junction morphologies presumably corresponding to discrete fusion intermediates, including prefusion contacts, hemifusion-like states, and complete OM fusions (Fig. 3). It is possible that OM fusions are initiated from the donor side, which carries the pilus machinery capable of establishing close intercellular contact. Subsequent progression may require one or more protein factors, encoded either by the conjugative system or the host, that catalyze or stabilize OM fusion. Supporting this possibility, we detected structured (“stapler pin” or “stitch-like”) complexes at the fusion interface. Together, these data suggest that OM fusion is not merely a passive consequence of membrane crowding, but a regulated and protein-assisted process that contributes to conjugative junction stabilization and function. This observation is also strengthened by a recent study using fluorescence microscopy which described the occurrence of lipid mixing during conjugation (*52*). Consistent with prior reports of the occurrence of conjugation under extreme hydrodynamic shear, our observations support a model in which tight junction formation and OM fusion contribute to the exceptional mechanical resilience of mating pairs(*57*). Despite these insights, the mechanism by which donor and recipient cells dissociate after conjugation remains unresolved. The observation of OM fusion raises the question of how fused membranes are ultimately resolved once DNA transfer is complete. Further studies will be needed to determine whether membrane scission, protein-mediated disassembly, or other processes govern the separation of conjugation partners.

Prior cryo-ET studies of F-plasmid encoded T4SS under non-conjugating conditions revealed structurally distinct assemblies and supported a model for the T4SS assembly pathway, but they did not define the architecture of an active, secretion-competent machine (*13*). Subtomogram averages of the T4SS machinery from our conjugation setup display structurally distinct T4SS architectures from those described previously. Major structural transitions towards a substrate secreting state include structural rearrangements of the OMCC for the formation of a continuous open channel to the extracellular space and reorganization of the stalk. Notably, a subset of classes displayed an open OMCC in which the central cone (inner ring) of OMCC tilts ∼10-15° angle towards the IM creating 4 nm channel. This is the first structure of a T4SS in its gate open state and likely associated with OM fusion and transfer of nucleoprotein complex. Multiple other confirmations observed likely represent the different assembly/disassembly or substrate transfer intermediates. F and F-like T4SSs encode a set of auxiliary proteins that have been implicated in stabilizing the core complex, assembling the pilus, and facilitating substrate translocation (*12*). These proteins interact with the OMCC to form a network of protein–protein interactions, although the precise timing and molecular details remain unresolved. The appearance of additional densities decorating the OMCC under conjugative conditions may reflect the recruitment of such proteins, potentially serving as activation signals or as stabilizing elements required for channel opening (*12*). Notably, these densities were not detected under non-conjugating conditions (*13*), suggesting that channel opening is linked to their stable association.

It has been proposed that, prior to DNA transfer, the relaxosome is assembled at the plasmid *oriT* and docks on to T4SS via the T4CP (TraD in case of F-conjugation) forming a pre-initiation complex (*9*, *14*, *58*, *59*). Consistent with this model, the nucleic acid (V-like loop) like density observed beneath the T4SS could represent a plasmid-associated intermediate positioned for transfer, suggesting functional coupling between plasmid localization and the secretion machinery.

Our cryo-ET data supports a predominantly contact-dependent conjugation model. F pili are rarely detected at established conjugative junctions, whereas they are more commonly observed distal to the junction. This pattern is consistent with pilus retraction following mating-pair formation (*36*). Supporting an early-contact role, we captured a donor-recipient-donor triplet in which both donors closely approach the recipient without forming a conjugative junction (Fig. S9; Movie 20). In this apparent pre-junction state, multiple short pili were visible at the donor-recipient interface, consistent with a role for pili in mediating initial contact and drawing the two cells close by prior to T4SS engagement and stable conjugative junction formation (*36*).

Based on these observations, we propose a revised model of F-type conjugation (Fig. 6). Conjugation initiated when donor-encoded pili engages recipient cells and promotes close cell-cell contact, leading to formation of a tight junction. The junction is subsequently stabilized by outer-membrane fusion at the interface, which likely creates a continuous route across the recipient’s periplasm for DNA transfer. After junction formation, a pre-initiation complex comprising the conjugative plasmid and associated processing factors is assembled. The relaxase nicks the *oriT* to generate the transfer intermediate, which is delivered to the T4SS. The resulting nucleoprotein complex then traverses the secretion machinery and crosses the fused outer-membrane interface into the recipient. The mechanism by which the transferred DNA crosses the recipient inner membrane and reaches the cytoplasm remains unresolved; however, we hypothesize that local inner-membrane remodeling at the junction and/or other protein complexes could contribute to this step. In summary, this study, for the first time, provides an ultrastructural framework for F-type conjugation in its native, physiological context. We define key architectural features of the conjugative junction, including OM fusion intermediates, and identify conjugation-associated T4SS conformations consistent with channel opening and activation. By integrating these observations with prior genetic and biochemical models, our work depicts the sequence of envelope remodeling events during transfer and highlights candidate structural steps that could be targeted to reduce horizontal gene transfer and, ultimately, limit the dissemination of antibiotic resistance.

**Figure 6.**
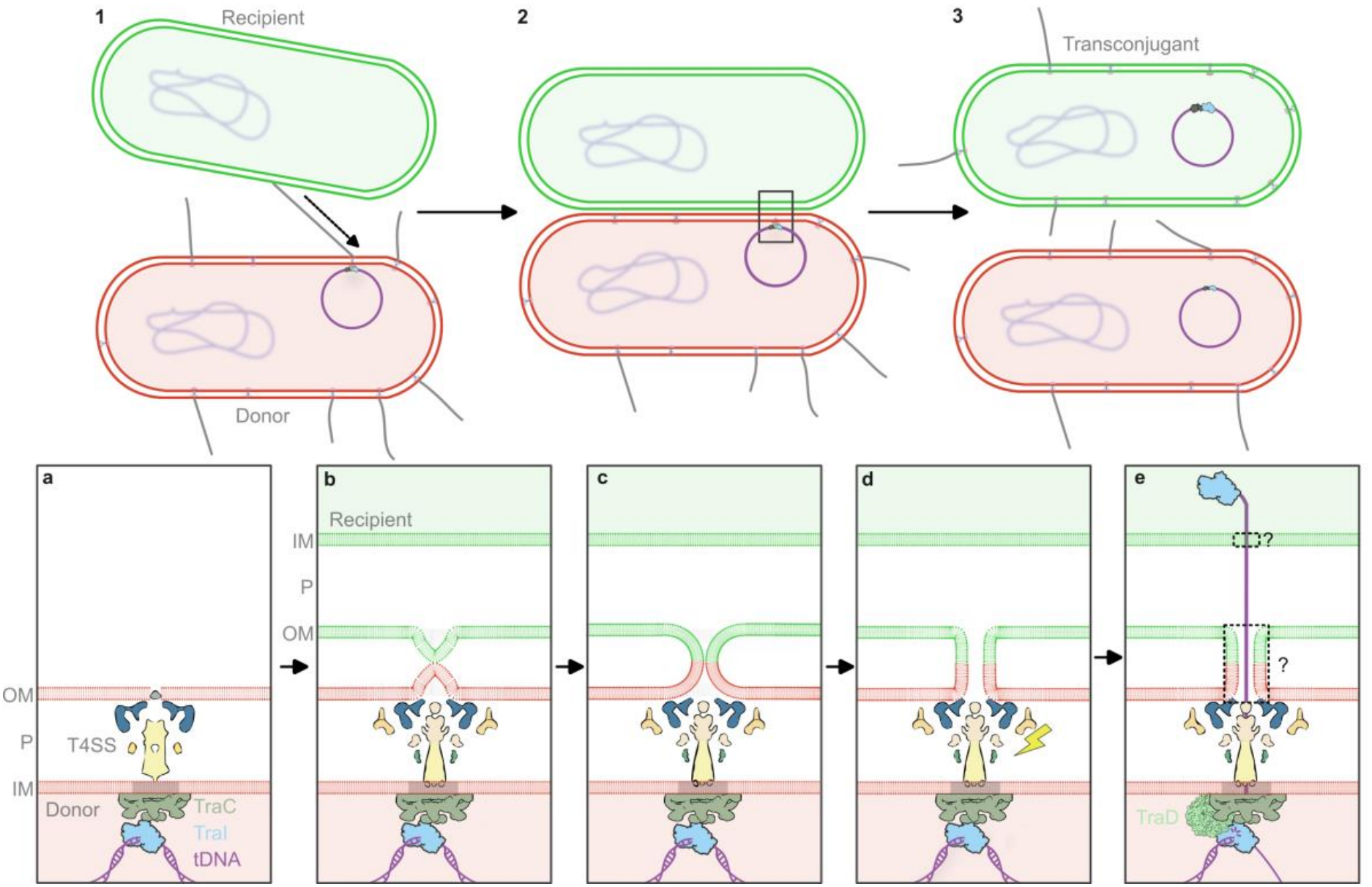
Model for bacterial conjugation. In F-like type IV secretion systems (T4SS), (1) DNA transfer via conjugation begins with the establishment of mating pairs, formed through the dynamic action of donor-expressed conjugative pili, which bring donor and recipient cells into close contact. (2) This interaction promotes the formation of a conjugative junction, characterized by the tight interaction of the outer membranes (OMs) of both donor and recipient and (a-b) is possibly accompanied by structural changes of the T4SS. Subsequently, the OMs undergo (b) bending, (c) hemifusion, and (d) complete fusion at the site of the T4SS, (e) establishing a continuous conduit for DNA transport. While the molecular factors driving pore formation in the OM remain unknown (indicated by “?”), the resulting fusion enables the transfer of the nucleoprotein complex into the periplasm (P) of the recipient. The mechanism by which the complex crosses the inner membrane (IM) is still unclear (?), but membrane invaginations observed in the recipient suggest a possible translocation pathway into the cytoplasm. (3) Once inside the cytoplasm, the transferred single-stranded DNA is converted into double-stranded DNA. The newly acquired plasmid enables expression of *tra* genes in the transconjugant, allowing it to function as a donor and initiate further rounds of conjugative transfer to neighboring cells.

Our CLEM-Cryo-ET approach allows direct *in situ* visualization and high-resolution structural characterization of conjugative junctions. However, cryo-ET provides only snapshots of the conjugation process, limiting inference of temporal sequence of events. In addition to this temporal limitation, the resolution of cryo-ET does not allow unambiguous molecular identification of fine structural features, such as nucleic acid-like densities and connecting densities (stapler, stitch). Further studies are required to fully understand the importance of the observed membrane remodeling (OM fusions and hemifusions) during conjugation and the mechanism of nucleoprotein complex transfer across the recipient inner membrane.

## Methods

### Bacterial growth conditions

All bacterial strains are listed in Supplementary Table 1. Bacteria were cultured in lysogeny broth (LB) at 37 °C unless stated otherwise. For solid media, LB was supplemented with 1.2 % (w/v) agar-agar. When required, media were supplemented with antibiotics (100 μg ml-1 ampicillin, 12.5 μg ml-1 chloramphenicol, 25 μg ml-1 kanamycin), arabinose, or IPTG as specified. The plasmids used in this study are listed in the Supplementary Table 2. For long-term storage, bacterial cultures were supplemented with 10 % (v/v) DMSO and stored at −80 °C.

### Strain and plasmid construction

Conjugative plasmid and chromosomal modifications were performed by homologous recombination using the λ-Red recombination system encoded in pKD46 as described previously (*60*). Briefly, bacteria were grown to mid-exponential phase (OD600 0.4-0.6) in LB supplemented with ampicillin (100 μg ml-1) and arabinose (0.2 %) at 30 °C. Selection markers were amplified by PCR using primers containing 40 bp flanking segments homologous to the desired region of insertion. PCR products were purified and transformed into electrocompetent cells. Transformants were selected on LB agar plates containing appropriate antibiotics. Primers used in this study are listed in Supplementary Table 3.

When necessary, flippase recognition target (FRT)-flanked *cat* and *aph* resistance cassettes were removed using Flp recombinase expressed from plasmid pCP20 (*47*). Plasmid construction was performed using NEBuilder HiFi DNA Assembly Master Mix (NEB) following the manufacturer’s protocol. All plasmid and chromosomal modifications were verified by PCR and DNA sequencing. Plasmids and primers used in this study are listed in Supplementary table 2 and 3, respectively.

### Conjugation assays

Donor and recipient strains were grown overnight in LB containing appropriate antibiotics for plasmid maintenance. Cultures were diluted 1:100 in fresh LB without antibiotics and grown at 37 °C with shaking (180 rpm). For reporter gene expression, cultures were grown for 1 h before adding inducer (125 μM IPTG for p*ssb*-FP and p*parB*-FP expression; 0.05 % arabinose for P*_araBAD_*-*ssb*-FP expression) and continuing growth for 2 h. Donor and recipient strains were mixed at a 1:3 ratio based on OD_600_ measurements and incubated at 37 °C for 3-6 h. Mixtures were adjusted to 1 ml final volume, and serial dilutions (10^-1^ to 10^-6^) were prepared. The final three dilutions were plated on media selective for transconjugants and donors, or transconjugants and recipients.

For minicell conjugation assays, bacterial minicells were isolated from 500 mL cultures by differential centrifugation to remove parental cells. Donor cells were grown as described above and adjusted to OD600 0.2. Equal volumes of minicells and donor bacteria were mixed and incubated at 37 °C. Samples were collected at 0, 30, and 60 min for microscopy analysis. Conjugation events were identified by the appearance of SSB-FP fluorescent foci within minicells, indicating successful plasmid transfer. Conjugation efficiency was determined as the number of minicells displaying an SSB-FP foci relative to the total amount of minicells surrounding a donor cell.

For characterization of conjugation efficiency in the presence of LPC, donor (EM13061) and recipient (EM12671) cells were grown to exponential phase, and LPC (2.5 mM in 50% EtOH; Sigma-Aldrich, L4129) was added to a final concentration of 100 µM. Equal volumes of donor and recipient cultures were then mixed and incubated at 37 °C for 1 h before plating on non-selective plates. Donors, recipients, and transconjugants were differentiated based on colony fluorescence.

### Fluorescence microscopy

For standard fluorescence microscopy, bacteria carrying reporter plasmids were grown for 1 h at 37 °C with shaking (180 rpm), induced with appropriate concentrations of IPTG or arabinose, and grown for an additional 2 h. Bacterial cultures were spotted on agarose pads (1.5 % agarose in PBS) and briefly air-dried before adding a coverslip.

For time-lapse microscopy, conjugation mixtures were spotted on agarose pads (1.5 % agarose in 1:5 LB: PBS). Images were acquired at 37 °C using a Nikon Eclipse Ti2 inverted microscope equipped with a 60×/1.45 oil Plan Apo Lambda phase objective and ORCA-FusionBT digital C15440 camera (Hamamatsu). Fluorescence imaging was performed using a Spectra III LED light source at 5 % power with 488 nm and 561 nm excitation wavelengths (100 ms exposure). Time-lapse images were captured every 5 min for 5 hours. Images were analyzed using ImageJ software.

### Sample preparation for cryo-LM -cryo-ET

Conjugation assay was set up by mixing a 1:1 ratio of donor and recipient with appropriate fluorescent reporters at 37 °C with shaking (180 rpm) for 15-20 minutes. 4µL of conjugation sample was mixed with 10 nm colloidal gold beads precoated with 1% BSA (Sigma-Aldrich, Australia). The mixture was added onto glow-discharged copper R2/2 Quantifoil holey carbon grids (Quantifoil Micro Tools GmbH, Jena, Germany). Grids were blotted for 6 s (under 100% humidity conditions) and plunged into liquid ethane using a Vitrobot Mark IV, FEI (Thermo Fisher Scientific).

### Cryo-light microscopy

These frozen-hydrated grids were clipped and imaged by a Leica correlative 2D cryo-light microscope with Thunder imaging system with 50X / 0.9 NA dry objective. The clipped grids were loaded onto the microscope stage which is equipped to maintain liquid N_2_ temperature using a transfer shuttle, which was also maintained at liquid N_2_ temperature. A standard imaging experiment is done according to the Leica manual. Briefly, Grids were brought to focus, and different fluorescent channel intensities and time of exposure were optimized. An overview of the grid was obtained in spiral scan mode in transmitted light. Different focus positions were set manually, and a focus map was obtained. Finally, a mosaic scan was used to create the final image of the grids in all the fluorescent channels. The cryo-LM map was analyzed in Fiji software to identify the grid square harboring the mating pair. With the help of finder grid letters, the precise positions where conjugation reporters were noted down and correlated with TEM imaging.

### Cryo-ET data collection and 3D reconstruction

After obtaining the cryo-LM map, the same grides were loaded onto the transmission electron microscope Titan Krios. A low-magnification Atlas image and search map were taken to get an overview of the grid and to precisely correlate the active conjugation mating pair on grids square for further higher magnification images and tilt series collection. Tilt series micrographs are obtained from FEI Titan Krios G4, 300 keV FEG transmission electron microscope (Thermo Fisher Scientific), equipped with a BioQuantum K3 Imaging Filter (slit width 20 eV), and a K3 direct electron detector (Gatan). Tilt series were collected automatically using FEI Tomography 5.10 from −51° to +51° at 3° intervals with a defocus of −8 μm, a total electron fluence of 150 e−/Å^2^ and a pixel size of 3.39 Å in cds movie mode. These tilt series movies were imported and motion-corrected using Motioncorr 3. The motion-corrected tilt series was automatically aligned using the fiducial seed model by in IMOD software version 4.11.5 (*61–63*) and subsequently binned four times (13.56 Å/pix). Tomo3D (version 2.2)(*64*) was used to generate the Simultaneous Iterative Reconstruction Technique (SIRT)-reconstructed tomograms from aligned tilt series. Data processing steps are done in the Scipion 3 software framework (*65*).

### Tomogram segmentation and visualization/3D segmentation

Visualization and segmentation of tomograms were performed using the Dragonfly software (https://www.theobjects.com/dragonfly/index.html) (*66*). Tomograms were pre-processed using built-in filters, including histogram equalization, gaussian, and unsharp filters. Neural network 7-class U-Net (with 2.5D input of 7 slices), was trained on tomogram slices to recognize the donor OM, donor inner membrane, recipient OM, recipient inner membrane, T4SS, pili, ribosomes and further fine-tuned to achieve high-quality segmentation for automated 3D segmentation. Additionally, the software’s built-in tools for exporting 2D images and creating 3D movies were utilized.

### Nile red labelling/lipid mixing

*S. enterica* donor and *E. coli* recipient cells were grown as described in previous section. Donor cells were washed with PBS and NileRed was added to a final concentration of 10 µM To allow for outer membrane stain, cells were incubated at room temperature for 1 hour under constant shaking. Cells were washed 4 times with 1× PBS to remove unbound stain. NileRed labelled donor cells were mixed with recipient cells and incubated at 37 °C. Samples were spotted on agarose pad at 0, 30, and 60 min for microscopy analysis. Fluorescence images were captured in Zeiss AxioObserver Z1 inverted epifluorescence microscope equipped with a 100×/1.45 oil objective and Axiocam 506 mono CCD camera HR. Fluorescence imaging was performed using a HAL 100 light source at 5 % power with 488 nm and 561 nm excitation wavelengths for GFP and NileRed, respectively with 100 ms exposure. Quantitative analysis of NileRed transfer was performed using BactoMate (*67*)

### Sample preparation for conjugation mixes for structural study

Donor minicells were purified as described previously (*50*, *68*). These donor minicells were mixed with recipient *E. coli mreB*^A125V^ cells in 10:1 ratio for 15 min at 37 °C allowed for conjugation. Allelic replacement of *mreB* with *mreB*^A125V^ results in thinner cell morphology (*53*). 4 µL of this conjugation mix was applied on freshly glow discharged grids and subjected to cryo-ET as described previously.

### Data processing and Subtomogram averaging

Tilt series were collected on donor cells on Krios G4, 300 keV FEG transmission electron microscope (Thermo Fisher Scientific), using tomography 5.10 from −51° to +51° at 3° intervals with a defocus of −5 μm, a total electron fluence of 150 e−/Å^2^ and a pixel size of 1.603 Å in cds movie mode. These tilt series movies are motion-corrected using Motioncorr 3. The drift corrected movies were used for CTF estimated and aligned using IMOD and subsequently binned 8 times (12.84 Å/pix). Tomograms were SIRT reconstructed on WARP deconvolved tilt series.

Further subtomogram averaging processing was done in EMAN2 software (*69*). T4SS complexes were identified from tomograms and manually picked. The 3D CTF corrected subtomogram were extracted from these tomograms at bin 4 (6.46 Å/pix). The extracted particles were used for generating de novo initial model via stochastic gradient descent. Subtomograms were then aligned and averaged using initial model as reference to get global alignment of the particles without applying symmetry. C13 symmetry was applied during further refinement (*13*, *70*).

Further, aligned subtomograms were subjected to multiple reference classification without symmetry. Classes with clear OMCC were further subjected to C13 symmetry and multiple reference classification focusing OMCC. Individual classes were further refined. For IMC focused alignment particles were recentred and refined using C6 symmetry. The whole image processing workflow is given in Fig. S10.

## Data availability

The data that support this study are available from the corresponding authors upon request. Subtomogram averages of the open and closed and pED208 encoded T4SS have been deposited in the EM Data Resource and are available under the accession codes EMD-69584 (open T4SS) and EMD-69585 (closed T4SS).

## Acknowledgements

Cryo-EM data were collected at the Ian Holmes Imaging Centre, Bio21, University of Melbourne. We thank members of the Ghosal and Erhardt lab for helpful discussions. Heidi Landmesser from Erhardt lab is acknowledged for technical assistance.

## Author contribution

Conceptualization-D.G., M.E. Study design-D.G., M.E., S.U., M.D.G. Strain construction, conjugation assay and fluorescence microscopy-M.D.G. CLEM– S.U. Cryo-ET data collection-S.U., M.D.J., D.C.S. Processing and analysis of cryo-ET data-S.U., D.C.S. D.G. Cryo-ET Segmentations-S.U. Subtomogram averaging-S.U., D.C.S., D.G. Writing-Original draft and figure preparation-S.U., D.G. Writing – review & editing, all authors; Funding acquisition-D.G., M.E.

---

**Supplementary Figure 1.**
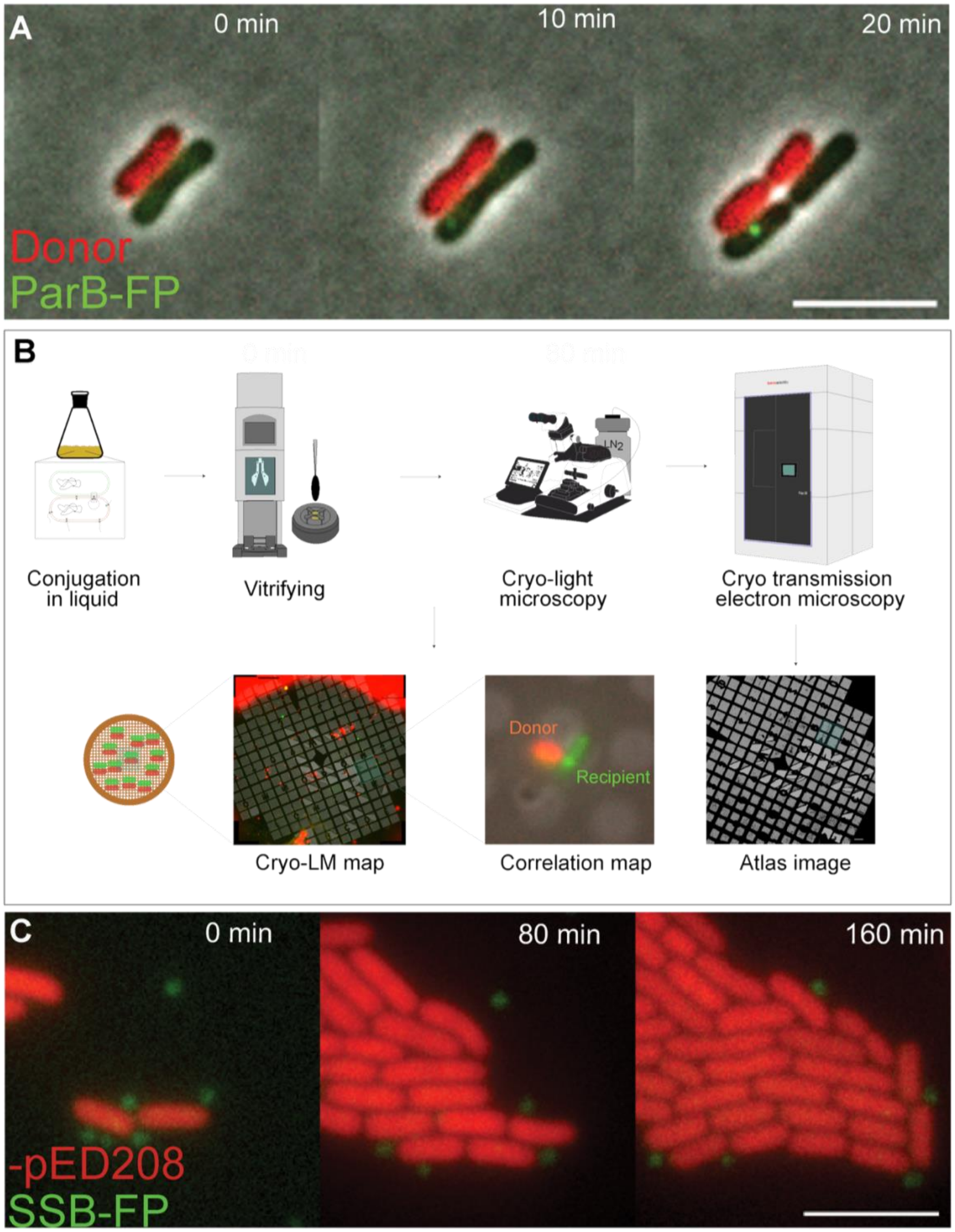
Establishment of cryo-LM and cryo-ET workflow. **A)** Time-lapse microscopy experiment showing transfer of pED208-*parS* from a donor constitutively expressing mCherry (red) into recipient cells expressing ParB-GFP (ParB-FP, green). **B)** Schematic diagram showing cryo-correlative light microscopy and cryo-electron tomography workflow. **C)** Control time-lapse experiment tracking SSB-mNeonGreen (SSB-FP) foci formation in minicells after interaction with cells lacking a conjugative system (-pED208). Minicells were isolated from *E. coli* Δ*minD* strain expressing SSB-FP. A, B: scale bar, 5 µm

**Supplementary Figure 2.**
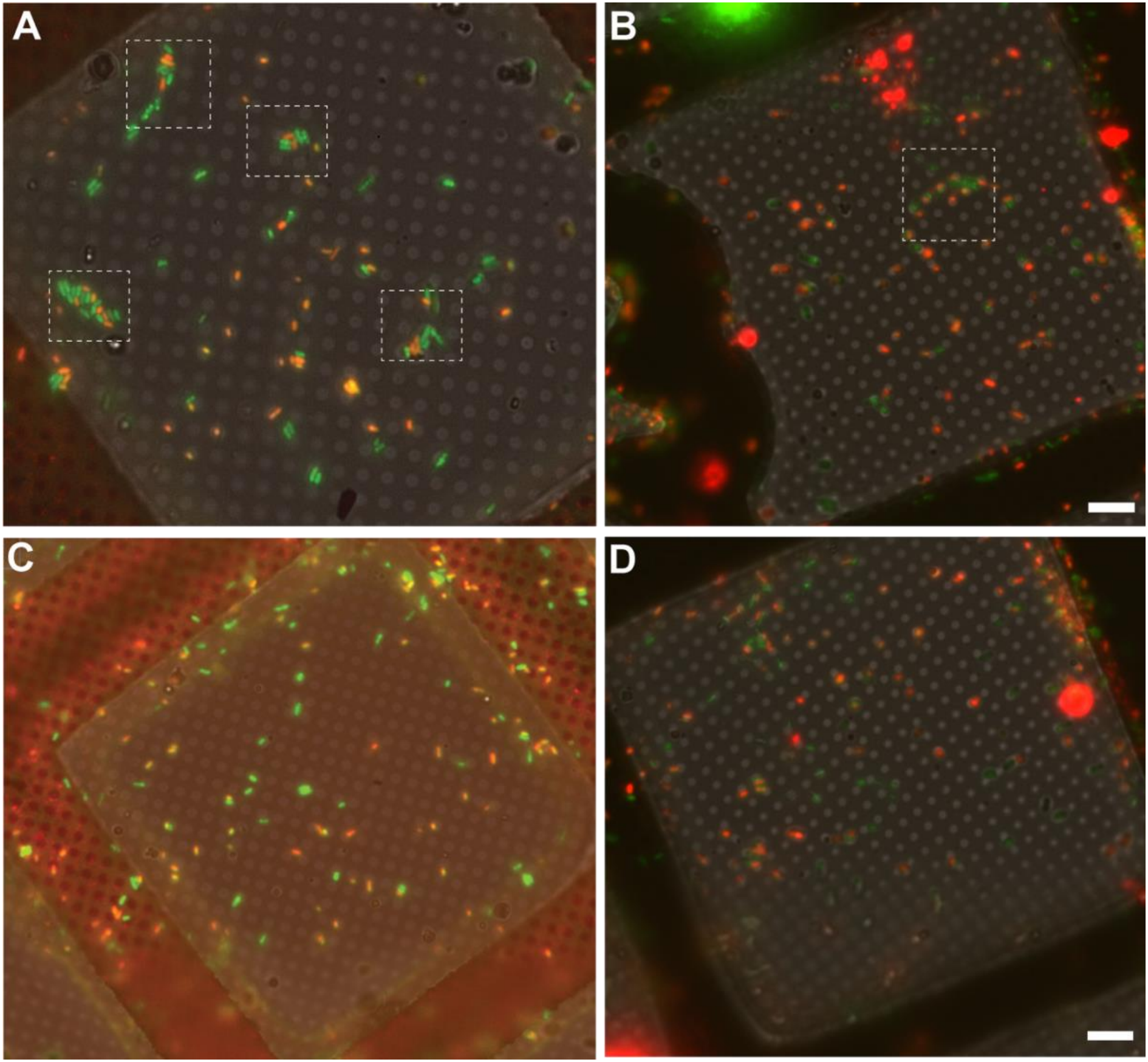
Cryo-LM images of different squares of the grids. A-D) Cryo-LM images of the grids with conjugating mating pairs are first scanned in the bright-field channel to get the overview of the grid, followed by scanning in the fluorescence channels (mCherry and GFP) which are finally merged to get a composite scan of the whole grid. White-dashed box indicates mating aggregates. Red-colored cells (mCherry) are donors. Recipient cells are shown in green (GFP). Scale bar: 10 µm.

**Supplementary Figure 3.**
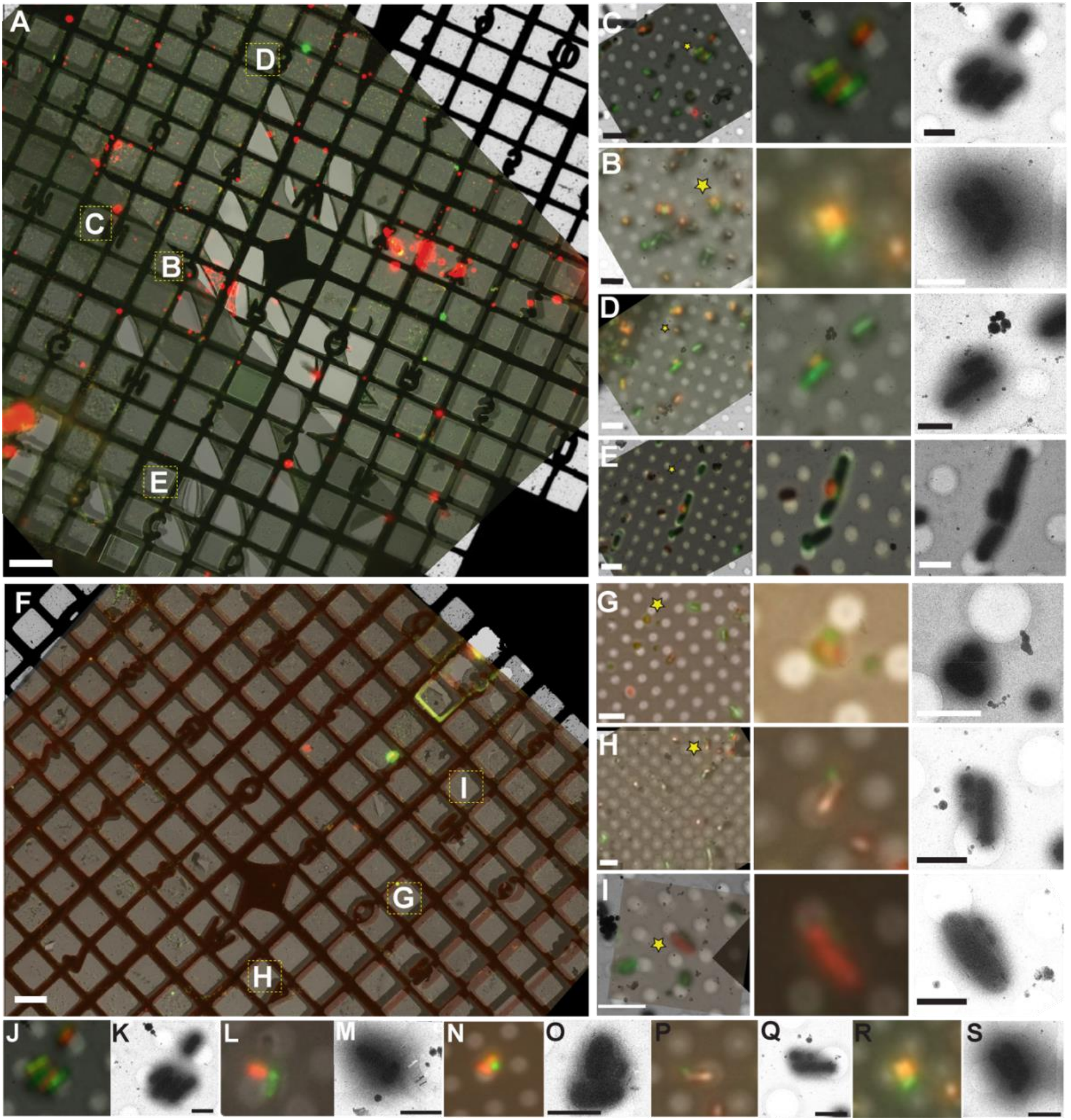
Establishment of cryo-LM and cryo-ET workflow. A-E) Overlay of cryo-LM map with atlas image from TEM. This composite map is obtained for conjugation between WT *E. coli* donor and recipient cells. A cryo-LM map was generated by spirally scanning the grid in the bright field channel to obtain the overview, followed by scanning in mCherry and GFP channel under cryogenic conditions. The resulting tile scan of the grid is merged to create a composite LM map of the grid. The same grid was subsequently screened on TEM to get the atlas image. The LM map was manually aligned and overlaid on the TEM atlas image using Image J software. Scale bar: 100 µm. **B–E)** Zoomed-in overlays of the cryo-LM map with TEM search maps of specific grid regions in A. Scale bar: 5 µm. The middle and right panels show magnified overlay images of the indicated (yellow star) mating pairs overlay and search images, respectively. Scale bar for the last panel: 2 µm. F) Overlay of cryo-LM map with atlas image from TEM and this composite map is obtained for conjugation between WT *E. coli* donor and recipient minicells. Scale bar: 100 µm. **G-I)** Zoomed-in overlays of the cryo-LM map with TEM search maps of specific grid regions in F Scale bar: 5 µm. The middle and right panels show magnified overlay images of the indicated (yellow star) mating pairs overlay and search images, respectively. Scale bar for the right panel: 2 µm. Red cells represent donor cells, and green cells represent recipient cells. **J-S)** Correlation of cryo-LM and TEM-search maps of the tomographic slices of the mating pairs showed in Main Figures 2 and 3. **J-K)** Cryo-correlation images of Figure 2A-D. **L-M)** Cryo-correlation images of Figure 2E-H. **N-O)** Cryo-correlation images of Figure 2I-L. **P-Q)** Cryo-correlation images of Figure 2M-P. **R-S)** Cryo-correlation images of Figure 3A-D 4A-C. Scale bars **J-S:** 2 µm

**Supplementary Figure 4.**
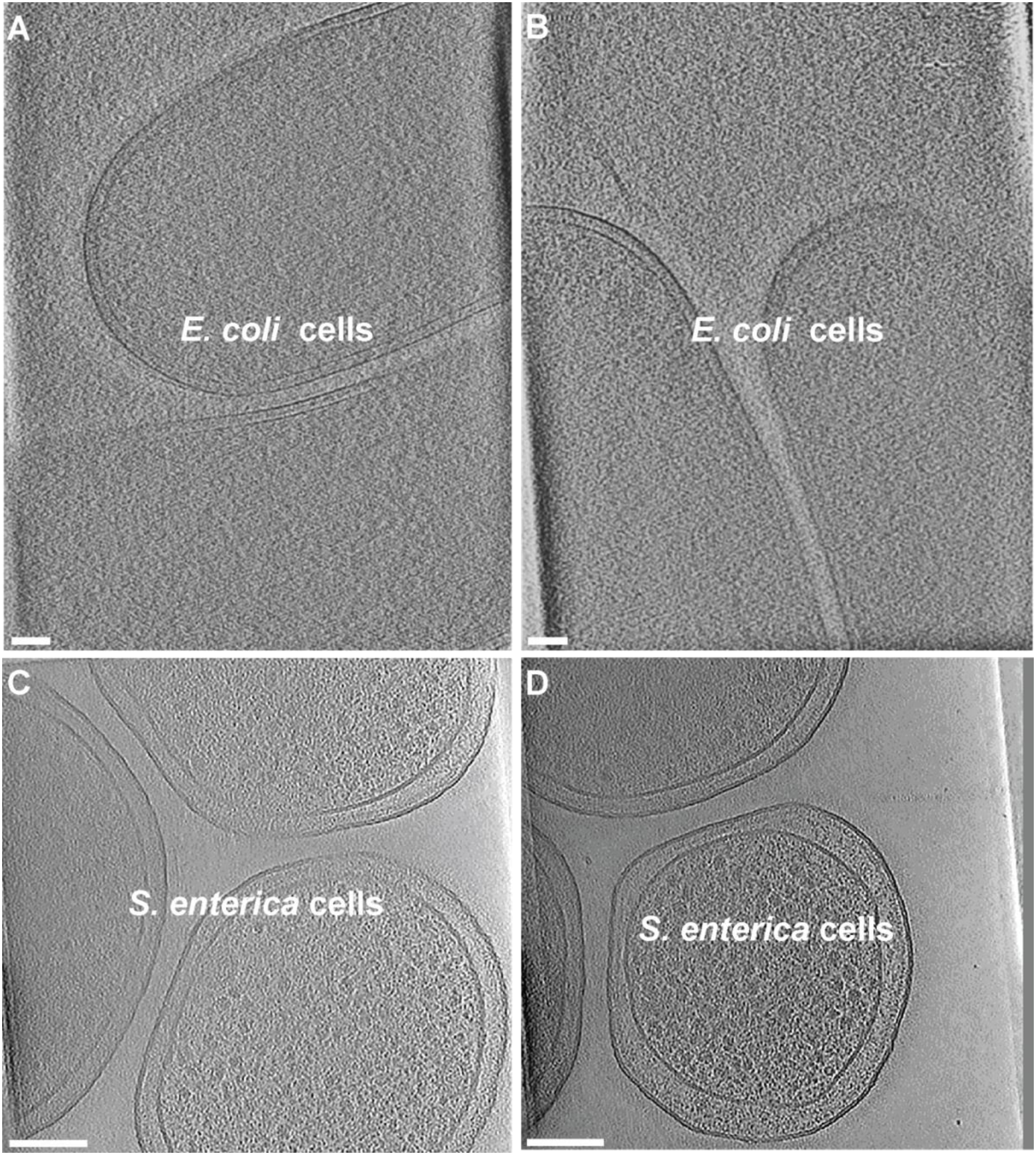
Cryo-ET analysis of the control set of cells. A-B) Tomographic slices of *E. coli* cells lacking the pED208 plasmid, positioned in close proximity but not forming conjugative junctions. **C-D**) Tomographic slices of *S. enterica* donor minicells positioned in close proximity but not forming conjugative junctions. Scale bar: 100 nm.

**Supplementary Figure 5.**
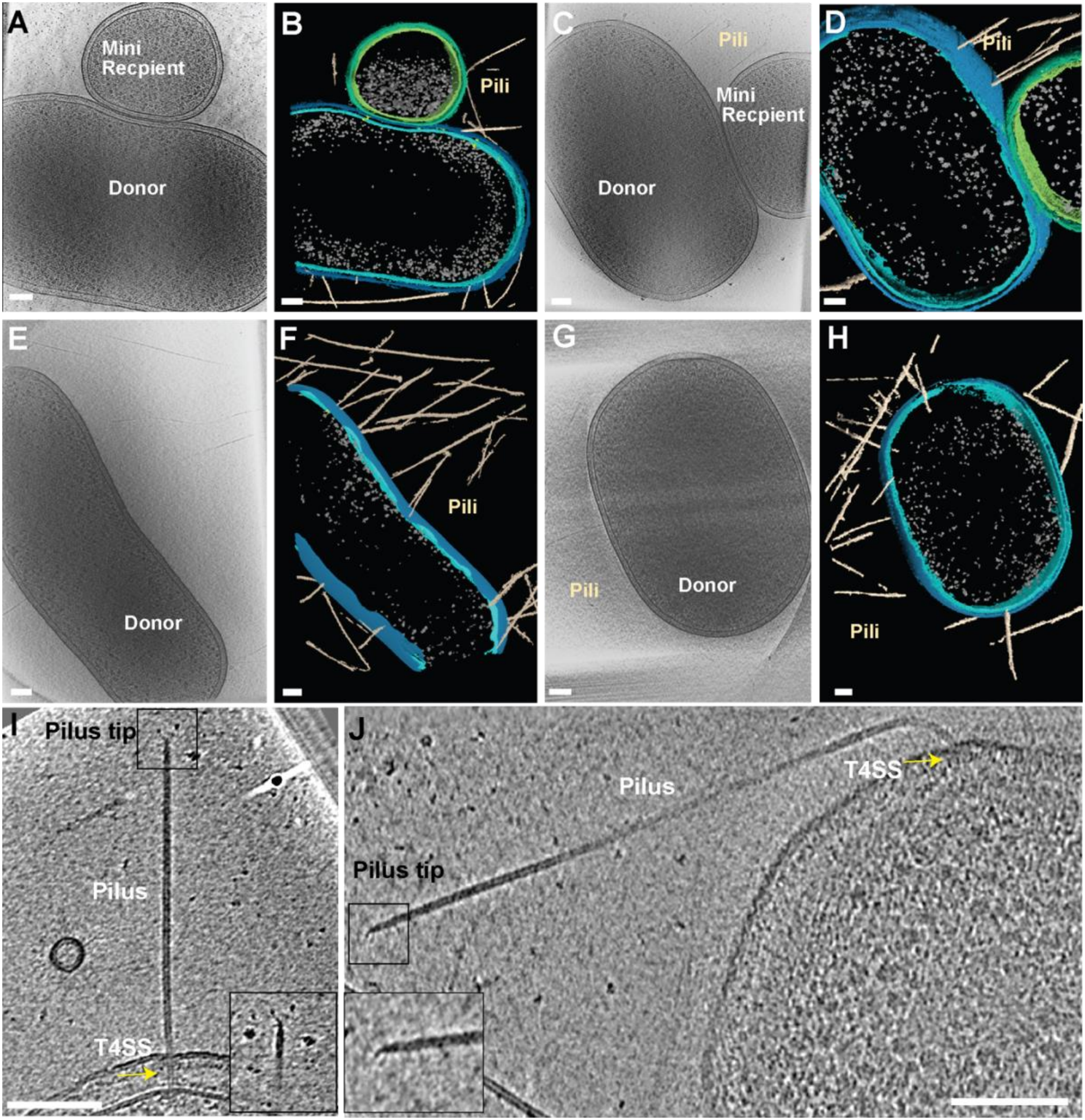
Role of F-pilus at the conjugative junction. A, **C)** 2D slice through a 3D tomogram and **B, D)** segmented volume of the WT mating pair formed between a donor and a recipient minicell forming tight conjugative junction flanked by pili. **E, G)** Representative tomographic slice and **F, H)** segmented volume of WT donor cells decorated with multiple pili throughout the cell surface. **I, J)** Tomographic slices of donor cells from the conjugation mix showing pilus with hook like pilus tip (inset zoom of the pilus tip) (also represented in main Figure 2R). These images also serve as evidence that and these pili arise from T4SS and not an artifact of vitrification or broken pili. The segmentation analysis of the volume shown here highlights the donor OM in Pacific blue, the inner membrane in cerulean, the recipient OM in lagoon green, and the inner membrane in lime green. Pili are highlighted in sandy yellow and grey for ribosomes. Scale bar: 100 nm.

**Supplementary Figure 6.**
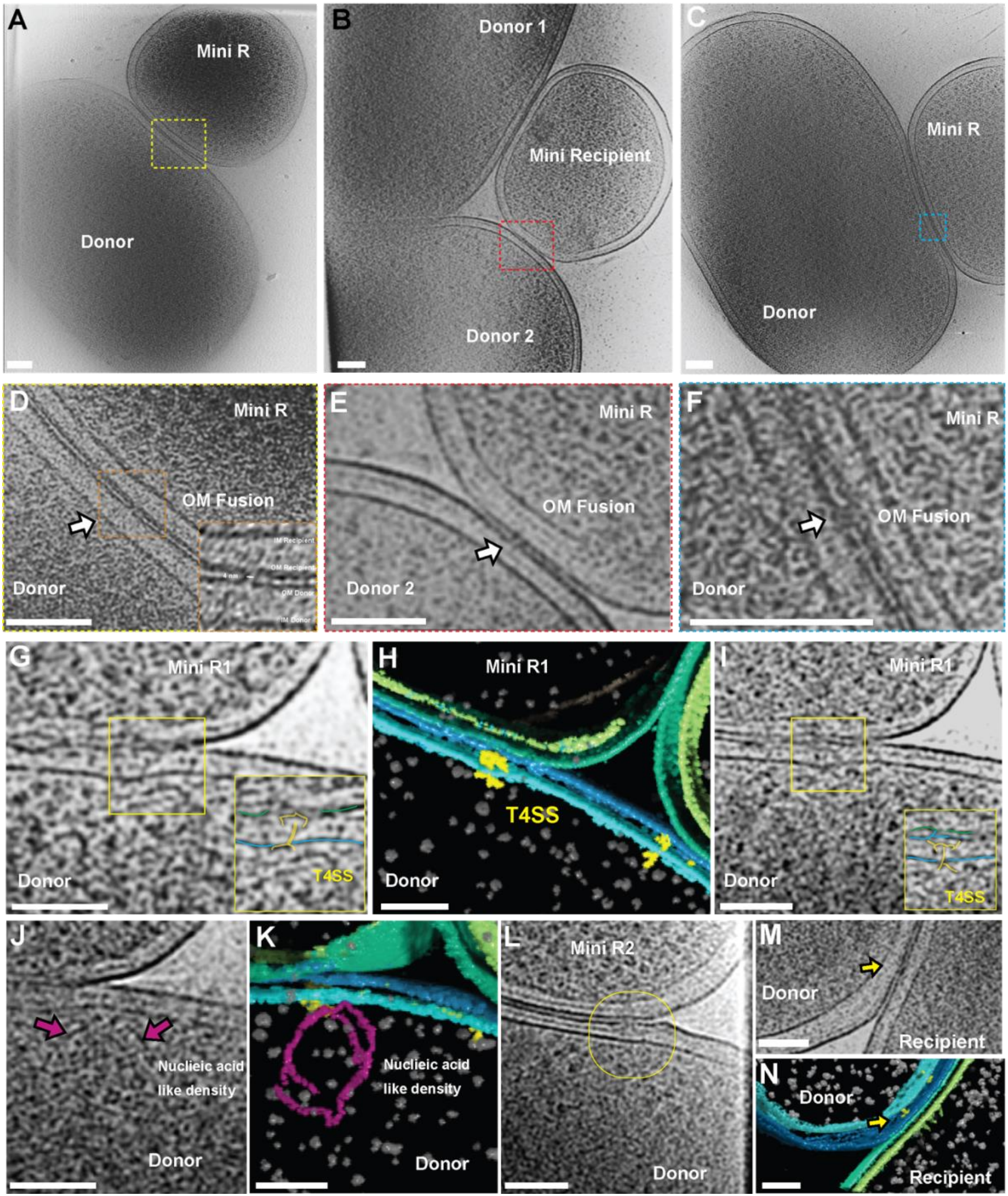
Additional examples of Cryo-ET imaging of the mating pair showing OM fusions T4SS, plasmid and additional features at the conjugational junction. A-C) Tomographic slices of three different mating pairs formed between WT donors and recipient minicells depicting outer membrane fusions at the conjugative junction. **D-F)** Enlarged view of conjugative junction showing the fused outer membranes of mating pair shown in the dotted yellow, red, and sky-blue boxes in A, B, and C, respectively. **G)** A Representative tomographic slice and **H)** 3D segmentation of the tomogram showing T4SS (yellow box and inset) in the donor cell membrane at the mating junction. **I)** Additional T4SS density (yellow box and inset) in the donor cell membrane at the mating junction. **J)** Representative tomographic slice and **K)** 3D segmentation of the mating pair showing nucleic acid-like ‘V’ density loop attached to the inner membrane of the donor indicated by the yellow arrows. **L)** Tomographic slice showing density from the donor’s periplasmic space connecting the recipient’s outer membrane. **M, N)** Additional tomographic slice and 3D rendered tomogram showing T4SS in the donor indicated by yellow arrows. Scale bar A-N = 100 nm.

**Supplementary Figure 7.**
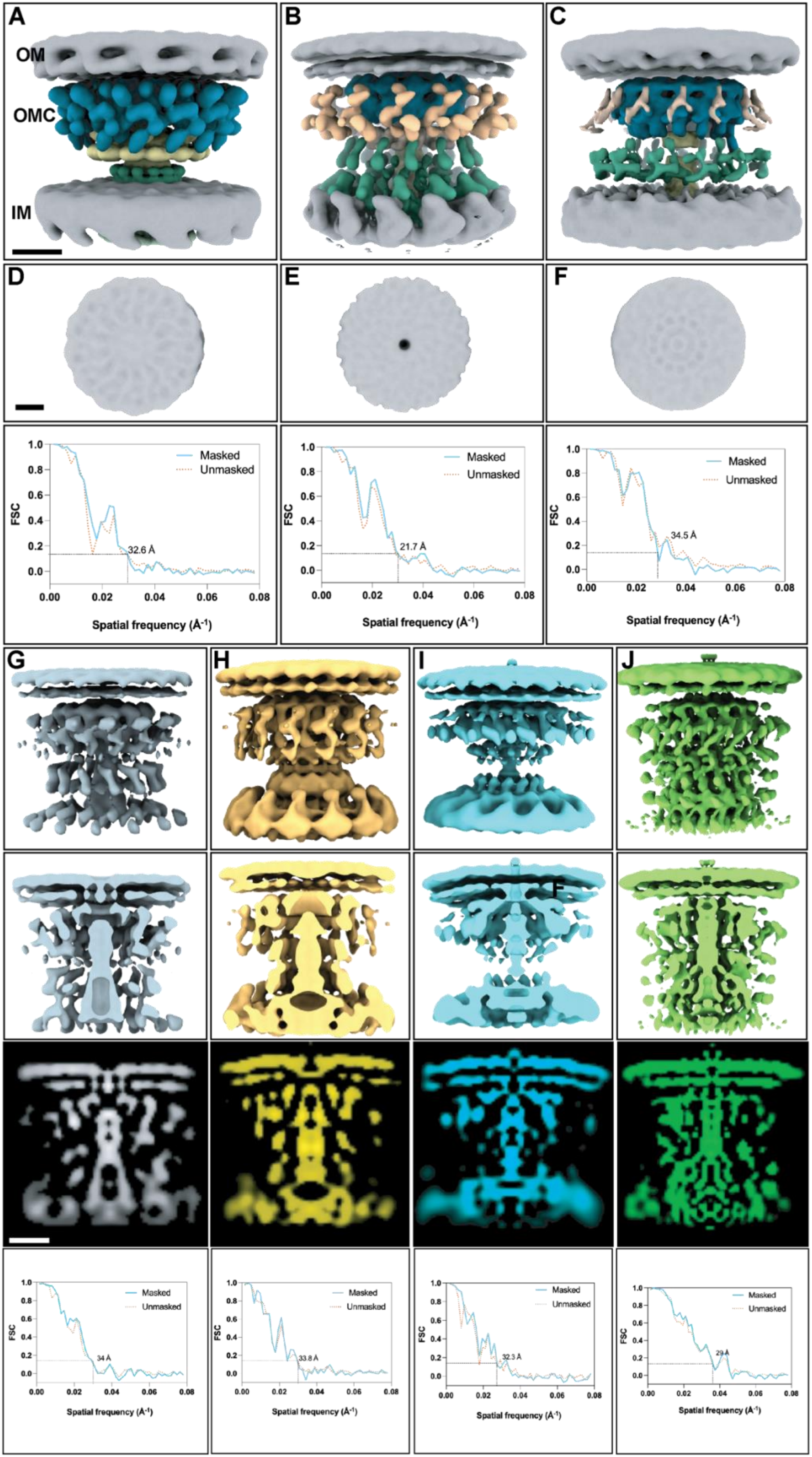
Multi-reference 3D classification of T4SS from conjugation environment. A-C) Central slice of the averages shown in main Fig. 4 showing OMCC with C13 symmetry. **D-F**) Top panel - top view of the averages shown in main Fig. 4. Bottom panel - Fourier shell correlation plots of the corresponding average in the top panel. **G-J)** Additional 3D classes of T4SS from conjugation environment obtained from multi-reference classification. Top panel - 3D surface rendering of the average. Middle panel - cutaway view. Bottom view - central slice of the averages shown above. Bottom panel - Fourier shell correlation plots of the corresponding averages in the middle panel. Scale bar: 10 nm.

**Supplementary Figure 8.**
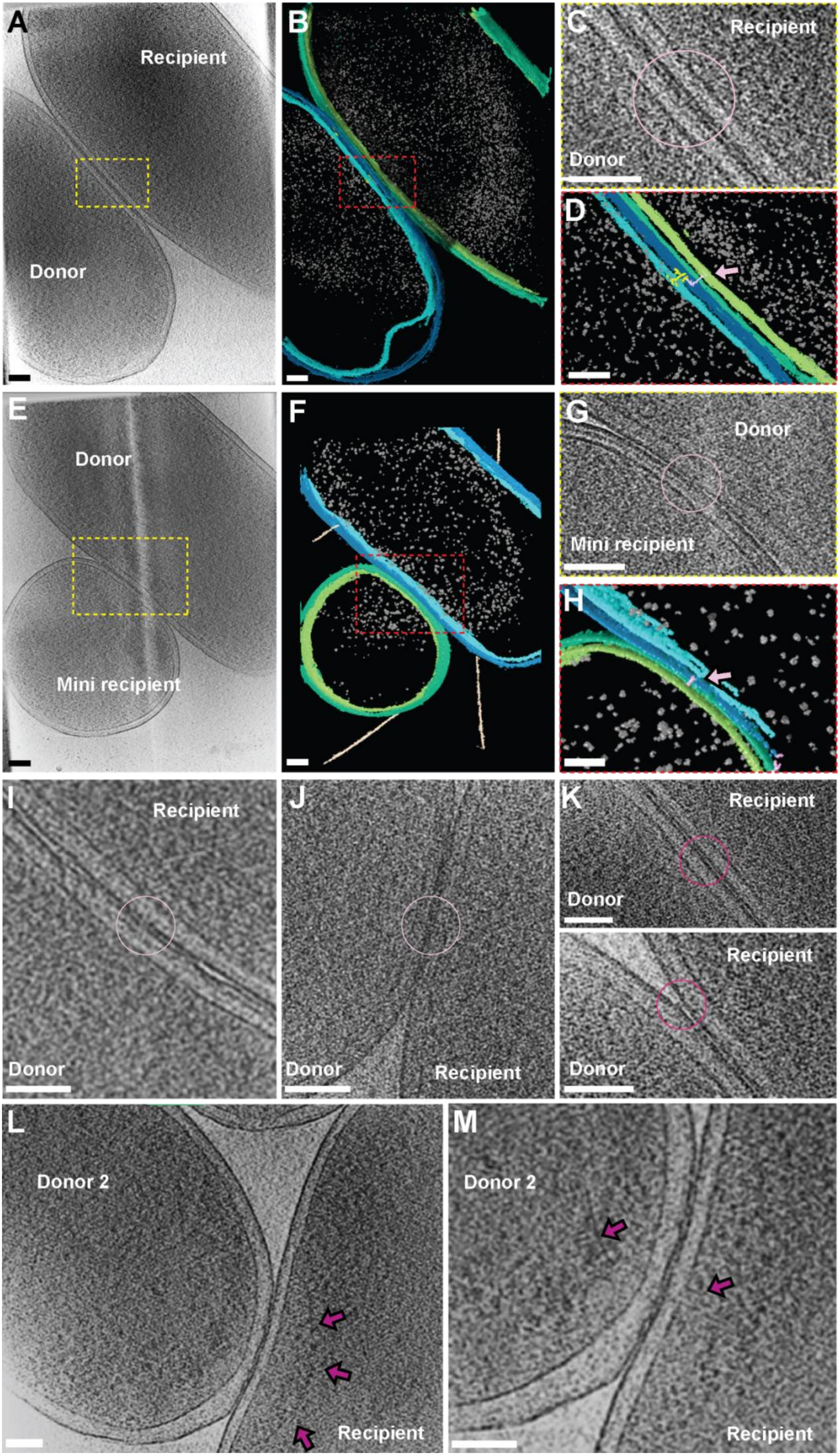
Additional morphological features of mating pairs uncovered by Cryo-ET imaging. **A)** 2D slice through a 3D tomogram and **B)** segmented volume of the WT mating pair formed between a donor and recipient tight extensive the conjugative junction. **C-D)** Zoomed in view of yellow (tomographic slice) and red (segmented volume) boxed region of A and B respectively showing connecting density (light pink circle and arrow). **E)** 2D slice through a 3D tomogram and **F)** segmented volume of the mating pair formed between a donor and recipient minicell forming tight extensive the conjugative junction. **G)** Zoom in of the tomographic slice **H)** 3D segmentation showing the connecting density (light pink circle and arrow) at the mating junction shown in E and F. **I-J)** Additional examples of connecting density (light pink circle) at the mating junction. **K)** Channel-like density at the conjugative junction (pink color circle). **L)** Tomographic slice of a mating pair showing long streak-like density decorated with ribosome-like densities within the recipient cell cytoplasm is indicated by the purple arrows. **M)** A tomographic slice showing a long streak in the donor cytoplasm and inner membrane invagination of the recipient cell. Scale bar: 100 nm. The segmentation analysis of the volume shown here highlights the donor OM in Pacific blue, the inner membrane in cerulean, the recipient OM in lagoon green, and the inner membrane in lime green. Pili are highlighted in sandy yellow. Connecting density is highlighted in light pink. Scale bar: 100 nm.

**Supplementary Figure 9.**
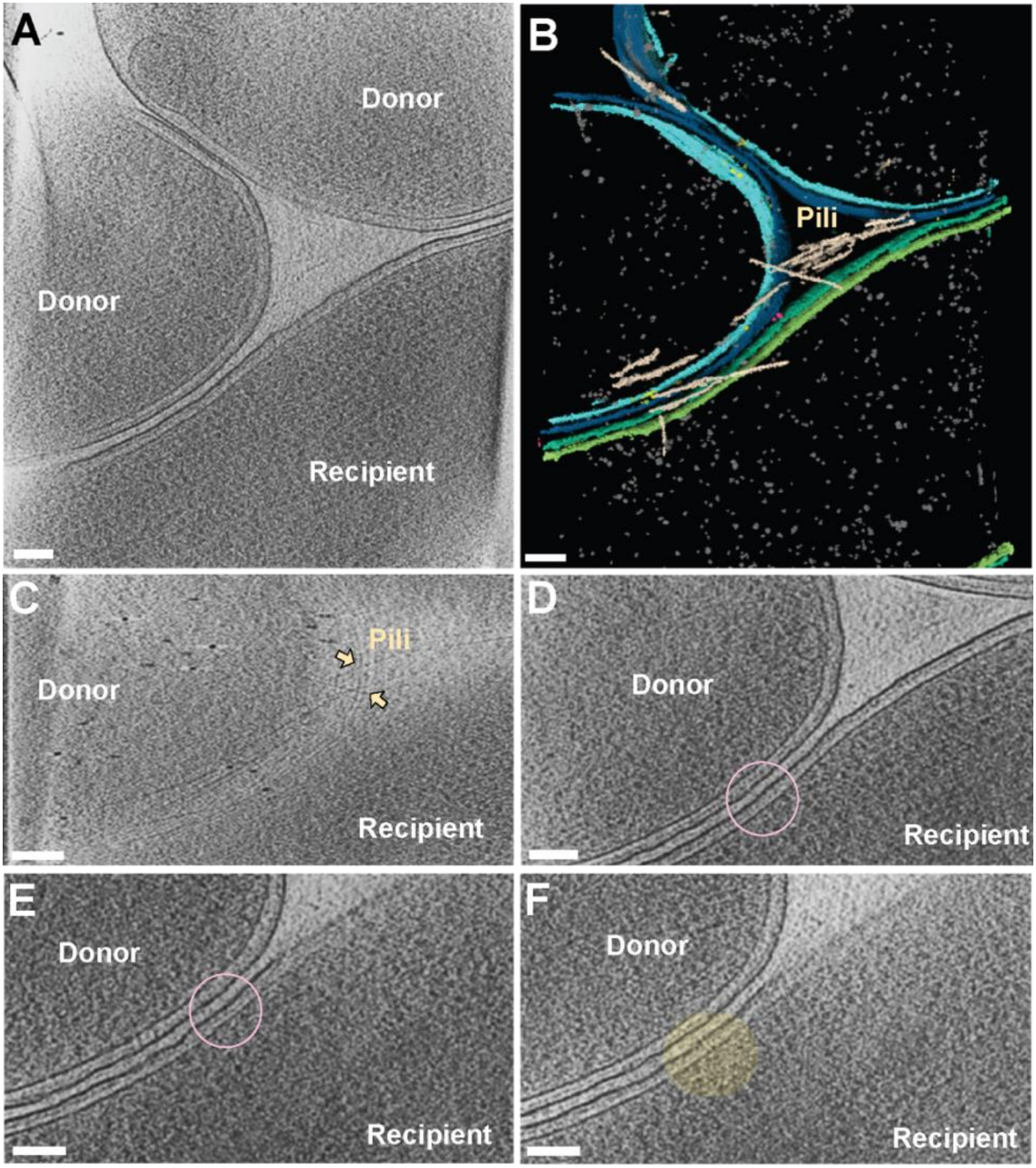
Role of F-pilus in conjugative junction formation. **A)** A 2D slice through a 3D volume of the mating pair formed between two WT donors and a recipient cell showing the formation of conjugative junction with numerous pili in the junction. **B)** The segmented 3D volume of the tomogram shown in A. **C)** Zoom-in view of the conjugative gap showing the pili indicated by the sandy yellow arrows. **D-F)** Different tomographic slices showing connecting densities in the gap. The segmentation analysis of the volume shown here highlights the donor OM in Pacific blue, the inner membrane in cerulean, the recipient OM in lagoon green, and the inner membrane in lime green. Pili are highlighted in sandy yellow. Scale bar: 100 nm.

**Supplementary Figure 10.**
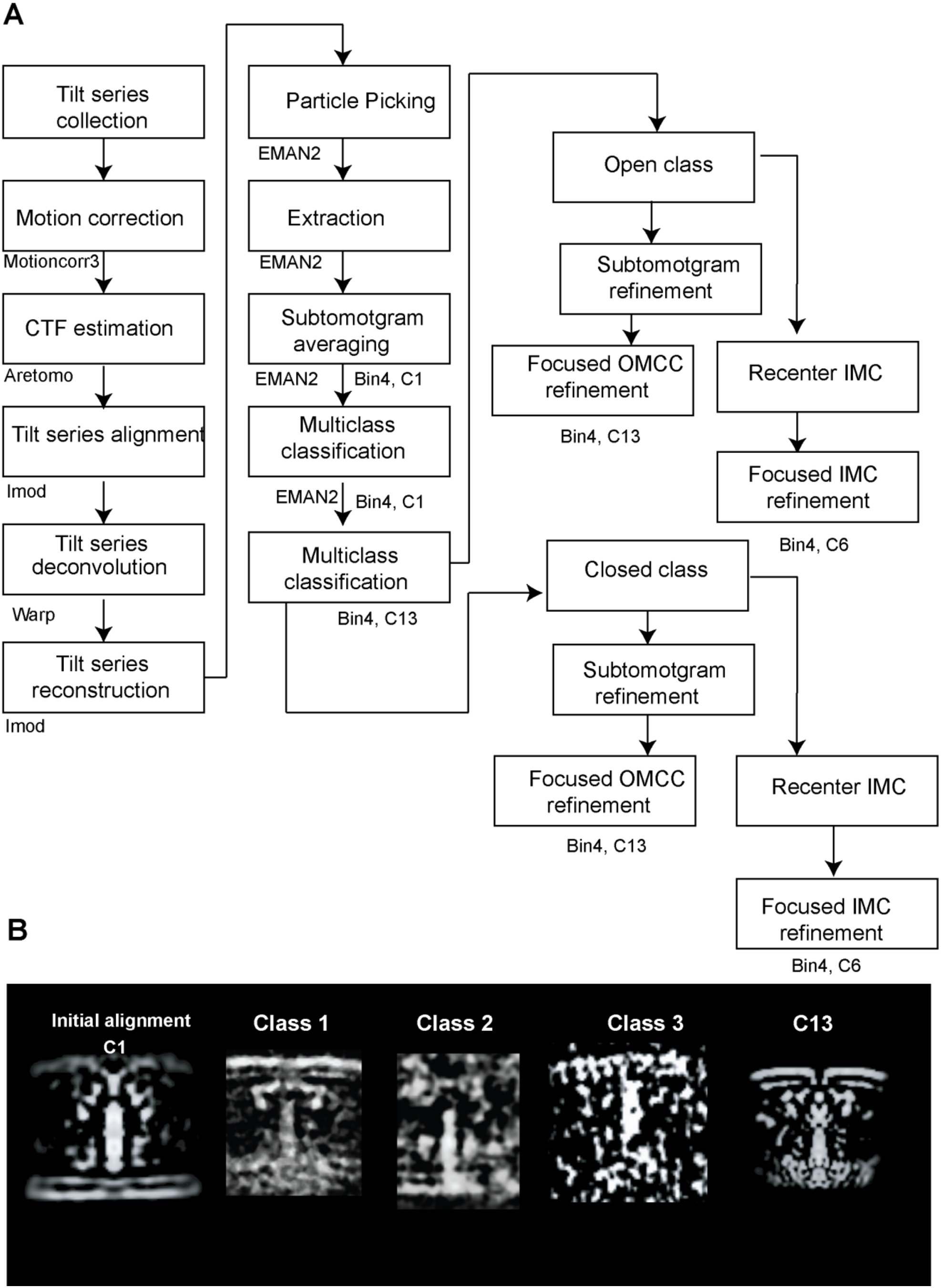
Image processing workflow for T4SS from conjugative mix. **A)** Tilt series movies were collected from Titan Krios using dose-symmetric scheme. Tilt series movies were drift-corrected by Motion corr and using Aretomo CTFs were estimated. Tilt series were aligned using IMOD and SIRT tomograms were reconstructed on deconvolved aligned tilt series via Warp software. T4SS particles were manually picked from these tomograms in EMAN2. Subsequently 3D subtomograms were extracted in EMAN2 and refined at bin4 with initially without imposing symmetry and further classified via multireference classification. Each class was further refined with C13 symmentry. For inner membrane complex subtomograms were recentered and refined with C6 symmentry. **B)** Class Averages of T4SS from conjugation mix obtained from multireference classification without imposing symmetry showed the classes with OMCC and thin stalk which further refined imposing C13 symmetry for OMCC.

## Supplementary Information Movie Legends

**SI Movie 1**

Time-lapse imaging showing DNA conjugation from bacterial *E*. *coli* donor cells constitutively expressing mScarlet-I, either lacking (left panel) or carrying the conjugative plasmid pED208 (right panel), to recipient bacterial minicells isolated from an *E*. *coli ssb*-*mNeonGreen* Δ*minD* strain. Scale bar: 5 µm and time in minutes is indicated (5 min/frame).

**SI Movie 2**

Tomographic movie moving through the z-axis showing the parallel interaction of WT mating pairs, including a single donor and flanking recipients along with three-dimensional (segmented) movie of the same mating pair.

**SI Movie 3**

Tomographic movie moving through the z-axis showing the interaction of WT mating pair, including a donor interacting perpendicularly with a recipient along with three-dimensional (segmented) movie of the same mating pair.

**SI Movie 4**

Tomographic movie moving through the z-axis showing the control set of *E. coli* cells (2 examples of tomogram) without pED208 plasmid.

**SI Movie 5**

Tomographic movie moving through the z-axis showing control set of *S. enterica* donor minicells (2 examples of tomogram) without pED208 plasmid.

**SI Movie 6**

Tomographic movie moving through the z-axis showing the interaction of two WT donor with a single recipient forming the mating pair along with three-dimensional (segmented) movie of the same mating pair.

**SI Movie 7**

Tomographic movie moving through the z-axis showing the interaction of WT donors with two recipient minicells in a consortium of mating pair along with three-dimensional (segmented) movie of the same mating pair.

**SI Movie 8**

Tomographic movie moving through the z-axis showing the interaction of a donor with a recipient along with three-dimensional (segmented) movie of the same mating pairs.

**SI Movie 9**

Tomographic movie moving through the z-axis showing the interaction of a donor with a recipient along with three-dimensional (segmented) movie of the same mating pairs.

**SI Movie 10**

Tomographic movie moving through the z-axis showing a donor along with three-dimensional (segmented) view of the same along with three-dimensional (segmented) view of the same mating pairs.

**SI Movie 11**

Tomographic movie moving through the z-axis showing a donor along with three-dimensional (segmented) view of the same along with three-dimensional (segmented) view of the same mating pairs.

**SI Movie 12**

Tomographic movie moving through the z-axis showing the interaction of WT mating pairs, including two donors and a recipient along with three-dimensional (segmented) view of the same mating pairs.

**SI Movie 13**

Tomographic movie moving through the z-axis showing the interaction of WT mating pairs, including a donor and two recipients along with three-dimensional (segmented) view of the same mating pairs.

**SI movie 14**

Tomographic movie moving through the z-axis showing the interaction of a donor with a recipient along with three-dimensional (segmented) movie of the same mating pairs.

**SI Movie 15**

Tomographic movie moving through z-axis showing T4SS in donor minicell membranes in the conjugation mix.

**SI Movie 16**

Tomographic movie moving through z-axis showing T4SS in donor minicell membranes in the conjugation mix.

**SI Movie 17**

Tomographic movie moving through z-axis showing T4SS in donor minicell membranes in the conjugation mix.

**SI Movie 18**

Tomographic movie moving through the z-axis showing the interaction of a donor with a recipient along with three-dimensional (segmented) movie of the same mating pair.

**SI Movie 19**

Tomographic movie moving through the z-axis showing the interaction of a donor with a recipient along with three-dimensional (segmented) movie of the same mating pair.

**SI Movie 20**

Tomographic movie moving through the z-axis showing the interaction of two donor with a recipient in the process of mating pair formation along with three-dimensional (segmented) movie of the same mating pairs.

